# Rapid specification of caudal spinal identities in human iPSC-derived motor neurons through synergistic modulation of PRC2 and morphogenic factors

**DOI:** 10.64898/2026.12.18.774665

**Authors:** Ken Ning, Benisa Zogu, Brijesh Kumar Singh, Aarnav Ziv Sareen, Victor Cassimiro Johnson, Ian Tindel, Sandeep Gundlapalli, WooHyun Kim, Ritchie Ho

## Abstract

Spinal motor neurons acquire distinct rostrocaudal identities that foundationally serve motor circuit organization. Reproducing these identities in human induced pluripotent stem cell (iPSC)-derived cultures is important for studying motor system development and disease, yet rapid specification of caudal spinal identities remains challenging. Here, we show that transient inhibition of Polycomb repressive complex 2 (PRC2) shifts HOX expression toward caudal spinal profiles during human motor neuron differentiation. Valemetostat, a dual EZH1/2 inhibitor, reduced global H3K27me3, and transcriptomic profiling across four human iPSC lines revealed increased expression of caudal HOX genes and motor neuron lineage markers. Building on this response, we developed PRELUDE (**PR**C2 inhibition-**E**nabled **LU**mbar motor neuron **D**iff**E**rentiation), a 14-day monolayer differentiation strategy that combines transient PRC2 inhibition with finely tuned morphogenic factor exposure. Within this framework, modulating GDF11, WNT, and retinoic acid signaling enabled rapid specification of caudal spinal identities, yielding motor neuron cultures with thoracic- and lumbar-associated transcriptional features.

## Introduction

Spinal motor neurons acquire distinct identities along the rostrocaudal axis^1^. Their axial position determines which motor columns and pools they form and which peripheral targets they innervate^2,3^. HOX transcription factors act in combination to encode positional information and cooperate with other transcription factors such as FOXP1 to specify motor neuron subtype and connectivity^4–7^. Studies of the developing human spinal cord have likewise identified distinct but overlapping HOX expression domains along the ventral spinal cord^8,9^. Capturing this regional diversity in vitro requires control over both motor neuron differentiation and axial patterning.

Extracellular signals influence when and where HOX genes are expressed. In human pluripotent stem cell-derived axial progenitors, the timing and duration of WNT and fibroblast growth factor (FGF) exposure can be varied to advance HOX expression toward more caudal profiles^1,10–13^. Growth differentiation factor 11 (GDF11), together with FGF signaling, can extend this progression toward lumbar-associated HOX expression^1,8,14,15^. Retinoic acid (RA) plays a complementary, stage-dependent role. It promotes rostral HOX expression in differentiating mouse neural progenitors, whereas in human axial progenitor protocols, the timing of the transition to RA helps determine which axial identity is carried into neural differentiation^1,14,16–19^.

These patterning signals act on HOX loci whose transcriptional competence is shaped by chromatin^20^. Polycomb repressive complex 2 (PRC2) deposits the repressive histone mark H3K27me3 through its catalytic subunits EZH1 or EZH2^21,22^. In mouse embryonic stem cell differentiation, regionalizing signals remove H3K27me3 from distinct HOX domains, and partial impairment of PRC2 permits expression of brachial HOX genes under conditions that normally generate cervical motor neurons^16^. PRC2-mediated repression helps confine caudal *Hox* gene expression to its normal axial domains during development. Conditional deletion of the core PRC2 subunit *Eed* led to ectopic expression of normally posterior *Hox* genes in the developing mouse brain^23^. In mouse embryos carrying a hypomorphic *Eed* allele, the expression domains of several *Hox* genes extended one segment farther rostrally^24^. Loss of the PRC2-associated factor EPOP similarly extended *Hoxa6* and *Hoxc6* expression into more rostral somites^25^. During motor neuron differentiation from mouse embryonic stem cells under cervical patterning conditions, a hypomorphic *Suz12* allele increased expression of *Hoxc6* and *Hoxa7*, which are normally associated with more caudal brachial levels^16^. We therefore asked whether transient pharmacological inhibition of PRC2 could promote caudal *HOX* expression and bias differentiating human motor neurons toward more caudal spinal identities.

Valemetostat, a dual EZH1/2 inhibitor^26^, reduced H3K27me3 and increased caudal *HOX* expression while preserving motor neuron lineage marker expression. By pairing valemetostat treatment with modulation of extracellular developmental signals, we developed PRELUDE, a systematic set of protocols that generate human iPSC-derived motor neuron cultures with thoracic- and lumbar-associated transcriptional features in 14 days. This protocol represents an advancement over several other protocols for generating caudally patterned spinal motor neuron cultures, which require multiweek differentiation schedules that subpassage and replate cultures or allow for less directed organoid outgrowth^27–29^. PRELUDE adds an epigenetic means of controlling rostrocaudal identity to morphogen-based differentiation and provides a rapid platform for investigating how spinal level shapes human motor neuron development and disease phenotypes.

## Results

### Pharmacological PRC2 inhibition promotes caudal HOX expression and early motor neuron differentiation

We first asked whether pharmacological inhibition of PRC2 could shift rostrocaudal patterning during the differentiation of human iPSCs into spinal motor neurons (Figure 1A). We used a modified directed motor neuron differentiation protocol (diMN-NB) in which Neurobasal replaced IMDM in the basal medium. We treated differentiating cultures for five days with valemetostat (VT, a dual EZH1/2 inhibitor), tazemetostat^30^ (TT, an EZH2 inhibitor), or A-395^31^ (an EED inhibitor), each at 1 µM, using DMSO as the vehicle control. All three inhibitors reduced H3K27me3 relative to total histone H3, with the largest reduction observed in VT-treated cultures. EZH1 and EZH2 protein levels showed no significant differences relative to vehicle (Figure 1B). At day 12, RT–qPCR across four iPSC lines showed that VT and TT increased HOXC9, HOXD9, and OLIG2 expression relative to vehicle, while HOXC6 did not differ significantly among conditions. The inhibitors differed most clearly in their effects on HOXD9, for which VT produced the strongest induction (Figure 1C). Representative immunofluorescence images showed more extensive NEFH-positive neurites in OLIG2-stained cultures treated with VT (Figure 1D), along with stronger HOXC9 staining (Figure 1E). Given its pronounced reduction of H3K27me3, induction of caudal HOX expression, and enhancement of neuronal differentiation, we selected VT for further characterization.

**Figure 1.**
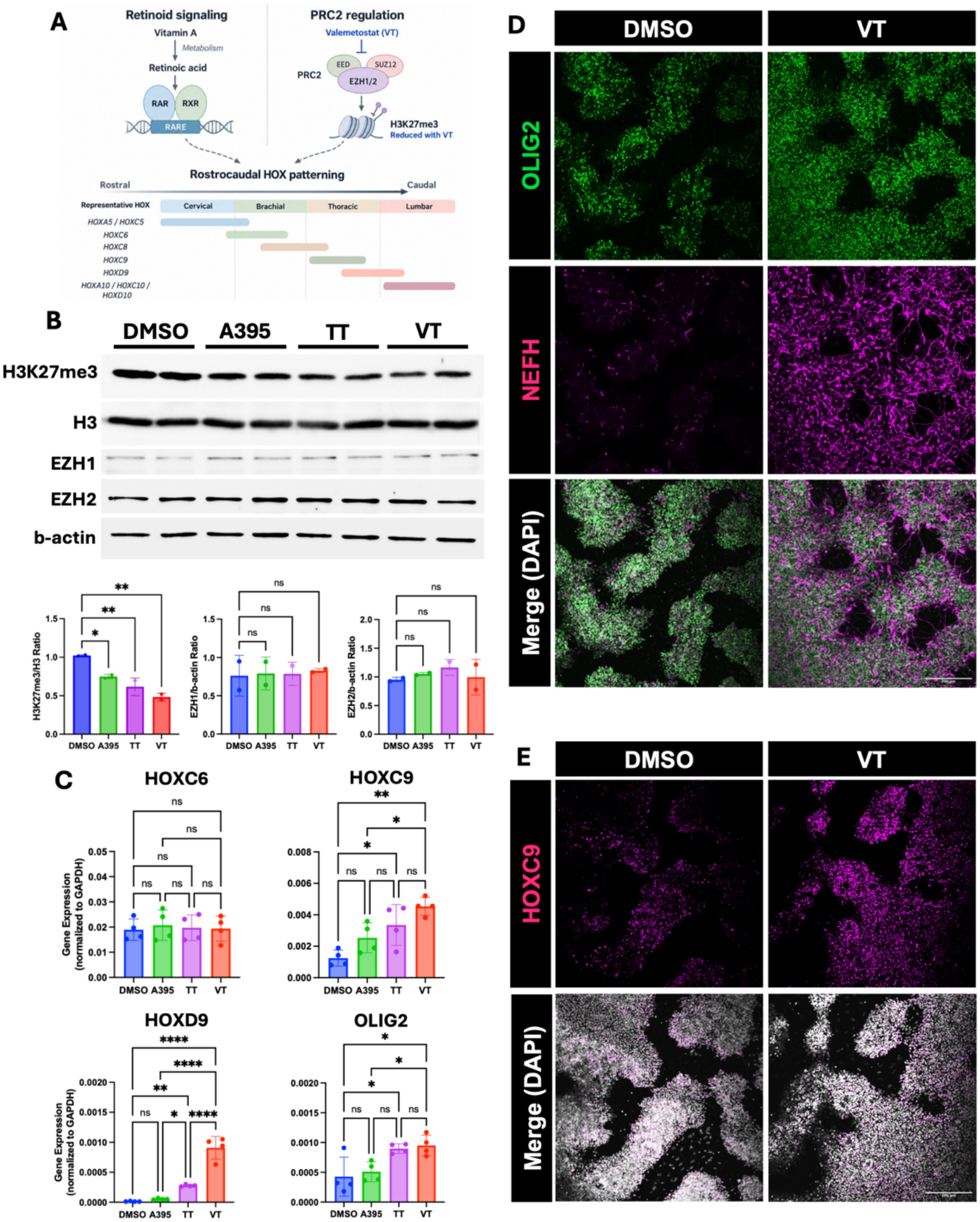
Effects of PRC2 inhibitors on H3K27me3 and caudal HOX expression. **(A)** Schematic of retinoid signaling and PRC2-mediated chromatin repression in relation to rostrocaudal patterning. Representative HOX genes are shown along the spinal axis. **(B)** Immunoblots of H3K27me3, total histone H3, EZH1, EZH2, and β-actin in day 12 cultures treated with DMSO or 1 µM A-395, tazemetostat (TT), or valemetostat (VT). Densitometry shows H3K27me3 normalized to total H3 and EZH1 and EZH2 normalized to β-actin (n = 2 iPSC lines, RH418 and RH489). Significance was assessed by one-way ANOVA followed by Dunnett’s multiple comparisons test against DMSO. **(C)** RT–qPCR analysis of HOXC6, HOXC9, HOXD9, and OLIG2 in day 12 cultures under the same treatment conditions. Expression was normalized to GAPDH (n = 4 iPSC lines). Significance was assessed by one-way ANOVA followed by Tukey’s multiple comparisons test. In (B) and (C), bars show mean ± SD and each point represents one iPSC line. **(D)** Representative immunofluorescence images of OLIG2 (green) and NEFH (SMI32, magenta) in day 12 cultures treated with DMSO or VT. **(E)** Representative HOXC9 immunofluorescence (magenta) in day 12 cultures under the same conditions. Merged images in (D) and (E) include DAPI (gray). Scale bars, 200 µm. *P < 0.05, **P < 0.01, ****P < 0.0001. ns, not significant.

To determine whether the caudal shift extended across the *HOX* clusters, we performed bulk RNA sequencing at day 12 in four human iPSC lines treated with VT or DMSO from day 7 to day 12. Consistent with the RT–qPCR results, VT increased *HOXC9* and *HOXD9* expression with no significant change in *HOXC6*. VT also increased *HOXA9*, *HOXB6*, *HOXB7*, *HOXB8*, and *HOXC8* while reducing expression of more rostrally expressed genes, including *HOXC4*, *HOXC5*, *HOXD3*, and *HOXD4* (Figure 2A). The individual cell line profiles showed a consistent overall shift toward caudal *HOX* expression (Supplemental Figures 1A and 1B).

**Figure 2.**
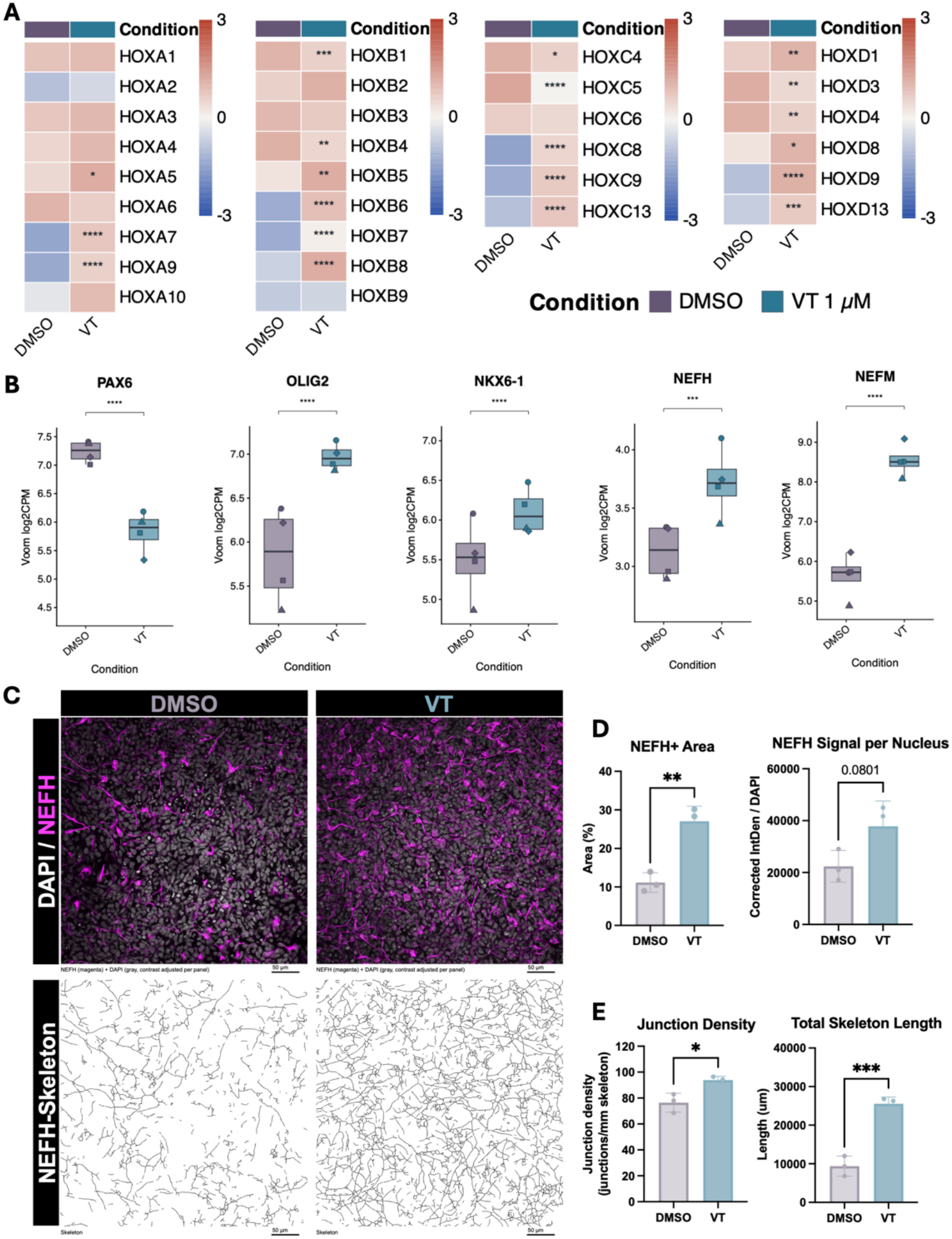
Valemetostat shifts HOX expression and expands NEFH-positive neurite coverage. **(A)** Heatmaps of HOXA, HOXB, HOXC, and HOXD gene expression in day 12 cultures treated with DMSO or 1 µM VT from day 7 to day 12. Colors show gene-wise z scores of mean voom-transformed log₂ counts per million (CPM) across four iPSC lines. Z scores were calculated across the four conditions in the full experiment (Figure 5A), and the DMSO and VT columns are shown. **(B)** Voom-transformed log₂ CPM for PAX6, OLIG2, NKX6-1, NEFH, and NEFM. Boxes show the median and interquartile range. Symbols identify RH353 (circle), RH418 (square), RH457 (triangle), and RH489 (diamond). In (A) and (B), asterisks indicate statistical significance for VT versus DMSO based on adjusted P values (* P < 0.05, ** P < 0.01, *** P < 0.001, and **** P < 0.0001). **(C)** Representative day 12 immunofluorescence images of DMSO- and VT-treated cultures from the RH489 iPSC line. NEFH immunoreactivity detected with SMI32 is shown in magenta and DAPI in gray (top). Skeletons derived from the NEFH-positive signal are shown below. Scale bars, 50 µm. **(D)** NEFH-positive area as a percentage of the imaged field (left) and background-corrected integrated NEFH fluorescence per DAPI-positive nucleus (right). For the right panel, integrated fluorescence was divided by the number of DAPI-positive nuclei in each field before averaging across fields within each iPSC line and condition. **(E)** Junction density (junctions per mm of skeleton) and total skeleton length (µm) in the NEFH-positive network. In (D) and (E), each point represents the mean across imaging fields for one iPSC line per condition (n = 3 lines). Bars show mean ± SD. P values were calculated using two-sided unpaired t tests. *P < 0.05, **P < 0.01, ***P < 0.001.

The shift in regional identity was accompanied by changes in markers of motor neuron differentiation. VT reduced expression of the neural progenitor marker *PAX6* and increased expression of *OLIG2* and *NKX6-1*, consistent with a shift toward a ventral motor neuron progenitor program. VT also increased expression of the neurofilament genes *NEFH* and *NEFM* (Figure 2B). In parallel, VT-treated cultures expressed higher levels of the postmitotic motor neuron markers *ISL1*, *ISL2*, and *MNX1*, the cholinergic genes *SLC18A3* and *SLC5A7*, and the neuronal gene *MAP2* (Supplemental Figure 1C). The induction of postmitotic and cholinergic markers alongside progenitor markers indicates that the response to VT extended across multiple stages of motor neuron differentiation by day 12.

To assess whether the transcriptional changes were accompanied by differences in neurite organization, we examined NEFH immunoreactivity in day 12 cultures (Figure 2C). VT increased the fraction of the imaged area occupied by NEFH-positive signal from 11.2% to 27.0%. Mean background-corrected integrated NEFH fluorescence per DAPI-positive nucleus was higher with VT, although the difference did not reach statistical significance (Figure 2D, P = 0.0801). Skeletonization of the NEFH-positive network revealed greater total skeleton length and higher junction density in VT-treated cultures (Figure 2E). Together, these findings show that transient PRC2 inhibition shifted *HOX* expression toward a caudal spinal profile while promoting motor neuron lineage differentiation and neurite network elaboration.

### PRC2 inhibition alters the expression of signaling genes implicated in caudal patterning

Having found that VT shifted HOX expression caudally while preserving motor neuron lineage signatures, we next examined its broader effects on the day 12 transcriptome. Relative to DMSO, VT upregulated 975 genes and downregulated 91 genes (Table S5). The upregulated genes included *MNX1*, *NEFL*, *NEFM*, and *CNTN2* and were enriched for processes related to embryonic development, morphogenesis, and synaptic signaling (Figures 3A and 3B). In the preceding marker analysis, VT-treated cultures showed a stronger motor neuron progenitor signature at day 12, providing a rationale for testing whether progenitor specification could be retained on a shorter differentiation schedule. To guide the choice of patterning cues for this schedule, we examined whether VT altered the endogenous expression of *GDF11* and members of the WNT and FGF families, given their roles in caudal patterning^1,8^. VT increased *GDF11* and reduced *FGF2* expression, with no significant change in *FGF8* (Figure 3C). Given the established role of GDF11 in promoting caudal HOX expression^1,8,32^, this increase may contribute to the caudal shift induced by VT. The FGF response varied by ligand, with *FGF5* increasing from a low baseline, *FGF2* decreasing, and *FGF8* showing no significant change (Figure 3C and Supplemental Figure 2A). PRC2 occupancy at the *Fgf5* promoter in mouse embryonic stem cells^33^ raises the possibility that the increase in *FGF5* reflects altered chromatin regulation during differentiation. VT also increased *WNT4* and decreased *WNT5A* expression (Supplemental Figure 2A). Both ligands have been implicated in maintaining *Lhx3* and *Lhx4* expression during median motor column (MMC) specification^34^. In VT-treated cultures, these ligand changes coincided with increased *LHX4* expression (Table S5), while *LHX3* showed no significant change (Supplemental Figure 1C). The lateral motor column (LMC)-associated genes *LHX1* and *FOXP1* also responded in opposite directions, with higher *LHX1* and lower *FOXP1* expression (Supplemental Figure 1C)^6^. Thus, the caudal HOX shift was accompanied by changes in gene expression associated with motor column identity.

**Figure 3.**
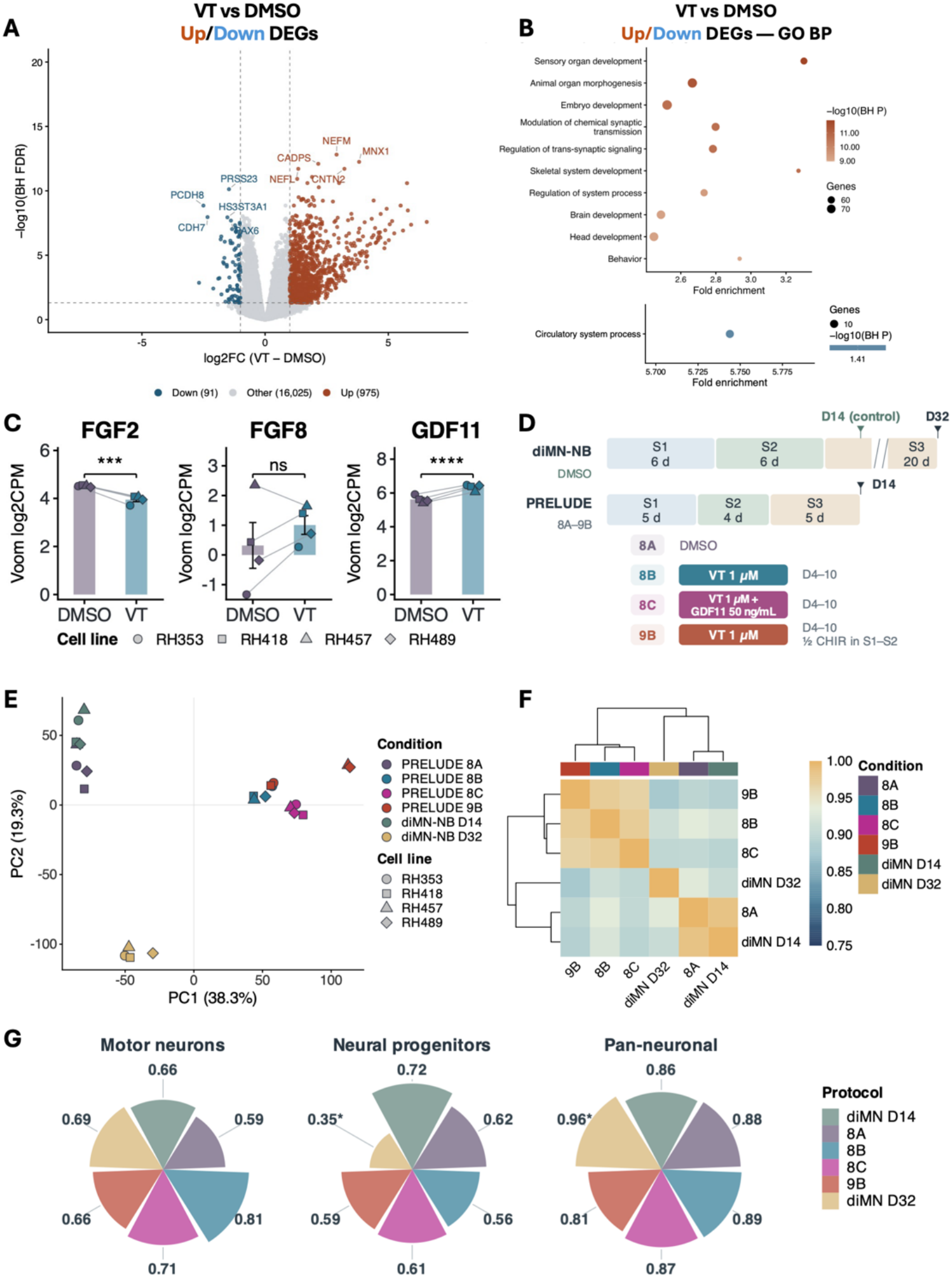
Transcriptomic effects of valemetostat and comparison of shortened differentiation conditions. **(A)** Volcano plot of differential gene expression between VT- and DMSO-treated day 12 cultures from four iPSC lines. Dashed lines indicate an absolute log₂ fold change of 1 and a false discovery rate (FDR) of 0.05. Upregulated and downregulated genes are shown in red and blue, respectively. **(B)** Gene Ontology (GO) biological process enrichment among genes upregulated (top) or downregulated (bottom) by VT. The x axis shows fold enrichment, dot size indicates the number of genes associated with each term, and color intensity represents −log₁₀ of the adjusted *P* value. **(C)** Expression of *FGF2*, *FGF8*, and *GDF11* in day 12 cultures. Bars show mean ± SEM across four iPSC lines, and lines connect matched samples. Asterisks indicate adjusted *P* values (*** *P* < 0.001 and **** *P* < 0.0001). ns, not significant. **(D)** Timelines for conventional diMN-NB and PRELUDE differentiation. Stages 1, 2, and 3 correspond to neural stem cell, motor neuron progenitor, and postmitotic motor neuron induction, respectively. PRELUDE conditions were DMSO (8A), 1 µM VT (8B), 1 µM VT plus 50 ng/mL GDF11 (8C), and 1 µM VT with half the standard CHIR99021 concentration during stages 1 and 2 (9B). VT and GDF11 were applied from day 4 to day 10 where indicated. Arrowheads mark RNA-seq collection at day 14 for PRELUDE and at days 14 and 32 for diMN-NB. **(E)** Principal component analysis of PRELUDE and diMN-NB transcriptomes. Each point represents one sample. Colors indicate conditions and symbols identify the four iPSC lines. **(F)** Pearson correlation heatmap and hierarchical clustering of condition-mean expression profiles across four iPSC lines. **(G)** Motor neuron, neural progenitor, and pan-neuronal marker scores. Sector radii and numbers show mean expression-percentile scores across four iPSC lines. Each marker set has its own radial scale. Asterisks indicate differences relative to day 14 diMN-NB based on adjusted *P* values (* *P* < 0.05).

We designed PRELUDE (PRC2 inhibition-enabled lumbar motor neuron differentiation) as a 14-day protocol comprising five days of neural stem cell induction, four days of motor neuron progenitor induction, and five days of postmitotic motor neuron induction. Compared with the full 32-day diMN-NB protocol, PRELUDE shortened the combined duration of the first two stages by 25% (from 12 to 9 days) and the third stage by 75% (from 20 to 5 days) (Figure 3D). Vehicle (condition 8A) and 1 µM VT alone (condition 8B) provided the baseline conditions. To test whether the VT-induced HOX shift could extend beyond HOXC9 and HOXD9 toward lumbar and sacral profiles, we supplemented VT-treated cultures with 50 ng/mL GDF11 (condition 8C). Given the changes in endogenous WNT ligand expression and the established role of canonical WNT signaling in caudal HOX induction^1,11^, we halved the CHIR99021 concentration during stages 1 and 2 to test whether caudal HOX induction in VT-treated cultures was sensitive to the level of canonical WNT stimulation (Figure 3D, condition 9B).

We compared day 14 PRELUDE cultures with diMN-NB cultures collected on days 14 and 32 to assess how VT exposure, patterning cues, and differentiation duration contributed to transcriptomic variation. PC1 explained 38.3% of the variance and separated all three VT-containing PRELUDE conditions from the DMSO-treated controls (Figure 3E). Hierarchical clustering based on Pearson correlations showed the same grouping. Conditions 8B, 8C, and 9B clustered together, while DMSO-treated 8A clustered with day 14 diMN-NB (Figure 3F and Supplemental Figure 3B). Within PRELUDE, the transcriptomic differences associated with GDF11 supplementation or reduced CHIR99021 were smaller than the separation associated with VT exposure (Figures 3E and 3F). PC2 explained 19.3% of the variance and separated day 32 diMN-NB from day 14 cultures (Figure 3E). Day 32 diMN-NB also formed a distinct branch from day 14 diMN-NB and 8A in the correlation-based clustering (Figure 3F and Supplemental Figure 3B). The consistent separation of day 14 and day 32 cultures generated with the same diMN-NB protocol suggests that differentiation duration was another important contributor to transcriptomic variation.

Next, we analyzed Gene Ontology enrichment among the 250 genes with the strongest loadings in each direction. Significant biological process terms for positive and negative PC1 loadings are listed in Tables S6 and S7, respectively. Genes with strong positive PC1 loadings were enriched for cilium movement, axoneme assembly, microtubule-based movement, and microtubule bundle formation (Supplemental Figure 2B). The full enrichment analysis also identified embryonic organ development and chordate embryonic development among the positive PC1 loadings, with both terms including *HOXC9* and *HOXD9*. Consistent with the enrichment of ciliary genes among the positive PC1 loadings, *CFAP126* was among the top-ranked condition-associated genes in each of the three VT-containing conditions (Supplemental Figure 3A). Thus, the separation of VT-treated cultures along PC1 captured differences in ciliary gene expression alongside developmental changes associated with caudal patterning. Genes with strong positive PC2 loadings were enriched for embryonic morphogenesis, cell fate commitment, and sensory organ development, whereas genes with strong negative PC2 loadings were enriched for synaptic signaling, synapse organization, and regulation of membrane potential (Supplemental Figure 2C). With day 14 diMN-NB cultures toward the positive end of PC2 and day 32 cultures toward the negative end, these opposing enrichments were consistent with a shift from developmental patterning and fate specification toward neuronal maturation during extended culture.

We next compared spinal cord lineage signatures across differentiation conditions using 19 marker sets curated with reference to human and mouse spinal cord atlases^35–39^ and studies of motor neuron differentiation, neural progenitors, and ventral interneuron specification^40–43^. For each sample, we calculated the mean expression percentile of the retained genes in each marker set. In the rose plots, each sector represents one differentiation condition, and its radius indicates the mean marker score across four iPSC lines (Figure 3G and Supplemental Figure 3E). Motor neuron, neural progenitor, and pan-neuronal marker scores did not differ significantly between any day 14 PRELUDE condition and day 14 diMN-NB. Among the PRELUDE conditions, 8B had the highest mean motor neuron marker score. By day 32, diMN-NB cultures showed a lower neural progenitor score and a higher pan-neuronal score than at day 14, consistent with the PC2 loading analysis (Figure 3G and Supplemental Figures 3C and 3D). Relative to day 14 diMN-NB, all three VT-containing conditions showed lower V2a and higher dorsal excitatory interneuron marker scores, together with higher astrocyte and ependymal marker scores (Supplemental Figures 3D and 3E). PRELUDE 8C also showed higher GABAergic, glycinergic, and V3 marker scores, as well as a higher V1-associated *EN1* score^40^ (Supplemental Figures 3D and 3E). These profiles indicate that motor neuron marker expression was retained in the shortened cultures alongside changes in other spinal lineage-associated programs.

### PRC2 inhibition and exogenous developmental cues tune rostrocaudal patterning during motor neuron differentiation

Because PRELUDE 8C showed the highest mean expression of *HOXA10* and *HOXC10* among the conditions screened (Supplemental Figure 3A) and retained a motor neuron marker signature (Figure 3G), we compared it directly with day 14 diMN-NB across four iPSC lines. At day 14, *HOXC9* and *HOXC10* expression was significantly higher in 8C, whereas *HOXC6* did not differ significantly (Figure 4A). Across the HOX clusters, 8C also showed higher expression of *HOXA10*, *HOXD10*, and several HOX11 genes, together with lower expression of more rostrally expressed genes, including *HOXB1*, *HOXB2*, *HOXB3*, *HOXC4*, *HOXC5*, *HOXD3*, and *HOXD4* (Supplemental Figures 4A and 4B). The induction of HOX10 genes alongside *HOXC9* supported a shift toward a lumbar-associated profile, consistent with the overlapping expression domains of *HOXC9* and *HOXC10* in the developing human ventral lumbar spinal cord^9^.

**Figure 4.**
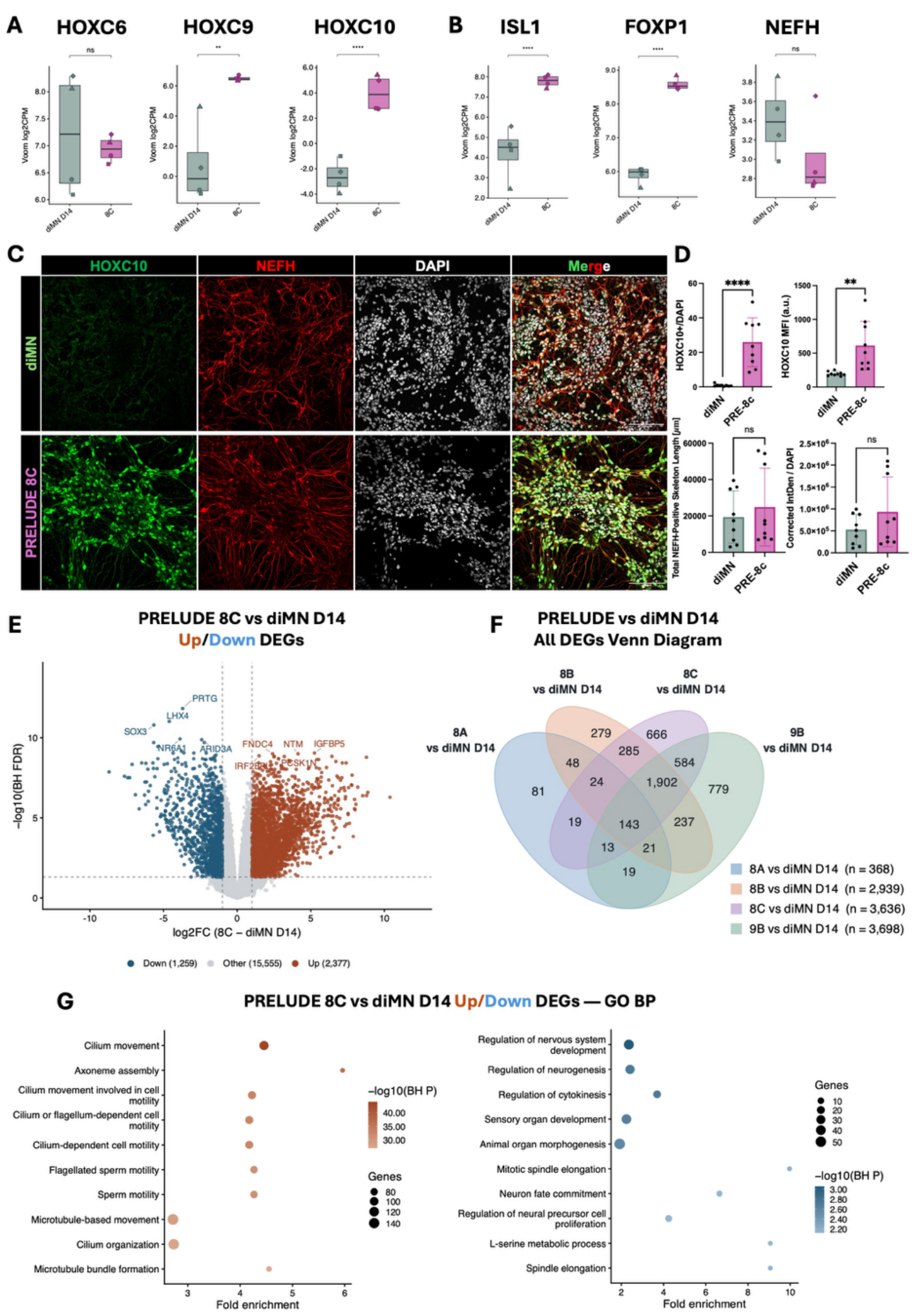
PRC2 inhibition and exogenous developmental cues tune rostrocaudal patterning during motor neuron differentiation. **(A and B)** Expression of the HOX genes *HOXC6*, *HOXC9*, and *HOXC10* (A) and the motor neuron-associated genes *ISL1*, *FOXP1*, and *NEFH* (B) in day 14 diMN-NB and PRELUDE 8C cultures. Each point represents one iPSC line (n = 4 per condition), and matching shapes identify the same line across conditions. Boxes show the median and interquartile range. Asterisks indicate adjusted *P* values for the 8C-versus-diMN-NB comparison (** *P* < 0.01, **** *P* < 0.0001). ns, not significant. **(C)** Representative day 14 immunofluorescence images showing HOXC10 (green), NEFH detected with SMI32 (red), and DAPI (gray). Scale bars, 100 µm. **(D)** Quantification of the percentage of DAPI-positive nuclei expressing HOXC10, background-corrected mean nuclear HOXC10 fluorescence, total NEFH-positive skeleton length, and background-corrected integrated NEFH fluorescence per DAPI-positive nucleus. Each point represents one imaging field (nine fields per condition from three iPSC lines). Bars show mean ± SD. Asterisks indicate two-sided unpaired *t* tests on field-level measurements (** *P* < 0.01, **** *P* < 0.0001). ns, not significant. **(E)** Volcano plot of differential expression in 8C versus day 14 diMN-NB. Red and blue indicate upregulated and downregulated genes, respectively, at Benjamini–Hochberg FDR < 0.05 and |log₂ fold change| ≥ 1. **(F)** Overlap of differentially expressed genes in each PRELUDE condition relative to day 14 diMN-NB, with upregulated and downregulated genes pooled. Counts indicate exclusive intersections. **(G)** Gene Ontology biological process enrichment among genes upregulated (left) or downregulated (right) in 8C relative to day 14 diMN-NB. Dot size indicates the number of genes contributing to each term, and color indicates −log₁₀ of the adjusted *P* value.

Direct comparisons among the VT-containing conditions resolved differences in the HOX expression profiles shown in Supplemental Figures 4A and 4B. Compared with VT alone (8B), VT plus GDF11 (8C) increased *HOXA10*, *HOXC10*, *HOXD10*, and *HOXD11* expression (all FDR < 0.001), while *HOXC9* did not differ significantly (Table S8). Reducing CHIR99021 in the presence of VT (9B versus 8B) yielded 937 differentially expressed genes, including lower expression of the caudal HOX genes *HOXC9*, *HOXD9*, *HOXA10*, and *HOXD10* (Supplemental Figure 5F). Thus, although the VT-containing conditions clustered together transcriptome-wide (Figures 3E and 3F), their HOX profiles distinguished them. Adding GDF11 extended the VT response to HOX10 and HOX11 genes, whereas reducing CHIR99021 attenuated part of the caudal HOX response, indicating that exogenous patterning cues remained important in shaping the rostrocaudal identity of differentiating motor neurons in vitro.

We next asked whether the caudal HOX shift was accompanied by changes in motor neuron marker expression. Relative to day 14 diMN-NB, 8C showed higher *ISL1* and *FOXP1* expression. Mean *NEFH* expression was lower in 8C, although the difference did not reach statistical significance (Figure 4B). The broader marker panel showed increased *LHX1* and *ALDH1A2* and reduced *LHX3* in 8C (Supplemental Figure 4C), a combination consistent with a lateral motor column (LMC)-associated transcriptional profile^5,6^. The same panel showed lower expression of the progenitor-associated genes *PAX6*, *NES*, *OLIG2*, and *NEUROG2* in 8C (Supplemental Figure 4C).

Immunofluorescence showed a higher fraction of HOXC10-positive nuclei and higher mean nuclear HOXC10 fluorescence in day 14 8C cultures (Figures 4C and 4D). The increase in both measures indicates that the higher *HOXC10* transcript abundance was accompanied by a broader distribution of detectable HOXC10 protein across the culture. Total NEFH-positive skeleton length and integrated NEFH fluorescence per DAPI-positive nucleus did not differ significantly in the field-level comparisons (Figure 4D). The mean fraction of ISL1-positive nuclei was also higher in the 8C fields, while mean nuclear ISL1 fluorescence did not differ significantly (Supplemental Figures 5A and 5B).

**Figure 5.**
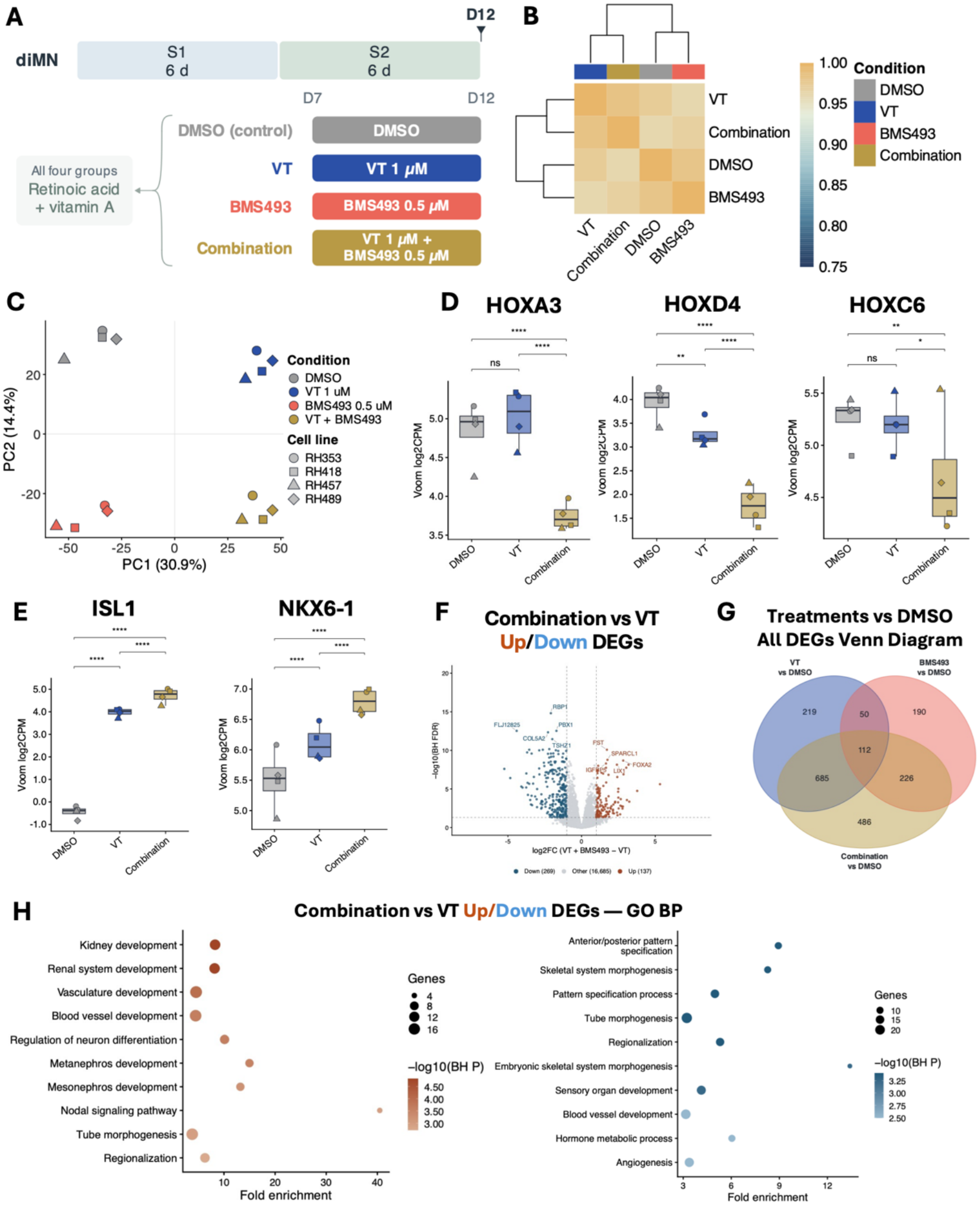
RAR inhibition attenuates rostral HOX expression while retaining select caudal responses to PRC2 inhibition. **(A)** Experimental design. All four diMN groups received retinoic acid and vitamin A. From day 7 to day 12, cultures received DMSO, 1 µM valemetostat (VT), 0.5 µM BMS493, or VT plus BMS493 (Combination). Cultures were collected for bulk RNA sequencing on day 12. **(B)** Hierarchical clustering of Pearson correlations calculated from condition-mean voom log₂ counts per million (CPM). **(C)** Principal component analysis of day 12 transcriptomes. Each point represents one sample. Colors identify treatments and shapes identify iPSC lines. **(D and E)** Expression of *HOXA3*, *HOXD4*, and *HOXC6* (D) and *ISL1* and *NKX6-1* (E) in DMSO, VT, and Combination cultures. Each point represents one iPSC line (n = 4 per condition). Boxes show the median and interquartile range. Brackets mark the indicated pairwise comparisons (* adjusted *P* < 0.05, ** adjusted *P* < 0.01, **** adjusted *P* < 0.0001). ns, not significant. **(F)** Volcano plot comparing Combination with VT alone. Red and blue indicate upregulated and downregulated genes, respectively (Benjamini–Hochberg FDR < 0.05 and |log₂ fold change| ≥ 1). **(G)** Overlap of differentially expressed genes for each treatment versus DMSO, with upregulated and downregulated genes pooled. Counts indicate exclusive intersections. **(H)** Gene Ontology biological process enrichment for genes upregulated (left) or downregulated (right) in Combination versus VT. Dot size indicates the number of genes contributing to each term, and color indicates −log₁₀ of the adjusted *P* value.

At the transcriptome level, 8C differed from day 14 diMN-NB by 3,636 genes, of which 2,377 were upregulated and 1,259 were downregulated (Figure 4E, Table S9). The three VT-containing conditions each had substantially more differentially expressed genes relative to day 14 diMN-NB than did the PRELUDE vehicle condition, which differed by 368 genes (Figure 4F and Supplemental Figures 5C–5E). A total of 1,902 genes met the differential expression criteria in all three VT-containing conditions and fell outside the 8A differential expression set (Figure 4F), consistent with the shared transcriptomic profile of the VT-containing conditions (Figures 3E and 3F). Day 32 diMN-NB differed from 8C and day 14 diMN-NB by 4,047 and 4,340 genes, respectively (Supplemental Figures 5G–5I). In 8C, upregulated genes were enriched for cilium movement, axoneme assembly, and microtubule-based movement (Figure 4G), echoing the enrichment among positive PC1 loadings (Supplemental Figure 2B). Downregulated genes in day 14 PRELUDE 8C cultures were enriched for regulation of neurogenesis, neural precursor cell proliferation, and neuron fate commitment (Figure 4G). At this endpoint, after postmitotic motor neuron induction, 8C cultures expressed lower levels of progenitor markers and higher levels of *ISL1* than time-matched diMN-NB cultures (Figure 4B and Supplemental Figure 4C). This later-stage profile complements the stronger motor neuron progenitor signature observed with VT at the end of progenitor induction on day 12 (Figure 2). Together, the two experiments suggest that VT strengthens the progenitor program during induction and that PRELUDE 8C cultures progress further toward a postmitotic motor neuron state on a shortened schedule.

Overall, the comparison with time-matched diMN-NB showed that PRELUDE 8C combined a more caudal HOX profile, supported by increased HOXC10 immunoreactivity, with stronger LMC-associated gene expression by day 14 (Figures 4A–4D and Supplemental Figures 4A–4C).

### RAR inhibition attenuates rostral HOX expression while retaining select caudal responses to PRC2 inhibition

Compared with VT alone in PRELUDE 8B, the addition of GDF11 in 8C increased expression of more caudal HOX genes and reduced expression of hindbrain-associated HOX genes. However, the cervical-associated genes *HOXA3* and *HOXC6* remained highly expressed (Supplemental Figure 6A). In the early chick neural tube and in differentiating mouse neural progenitors, RA promotes expression of selected rostral Hox genes^16,44^. In human axial progenitor cultures, the timing of RA exposure can influence brachial specification^8^. We therefore returned to the diMN system to test whether inhibiting retinoic acid receptor (RAR) signaling using BMS493, a pan-RAR inverse agonist^45^, could reduce rostral HOX expression in the presence of VT.

To assess the effect of RAR inhibition under the same retinoid conditions, we kept the RA and vitamin A content of the diMN medium constant across all four groups. From day 7 to day 12, cultures from four cell lines received DMSO, 1 µM VT, 0.5 µM BMS493, or both drugs, followed by bulk RNA sequencing at day 12 (Figure 5A). Correlation-based clustering grouped the two VT-containing conditions together and separated them from DMSO and BMS493 alone at both the condition and sample levels (Figure 5B and Supplemental Figure 6B). Principal component analysis similarly separated cultures by VT exposure along PC1 (30.9% of variance) and by BMS493 exposure along PC2 (14.4% of variance) (Figure 5C). Genes with positive PC1 loadings were enriched for embryonic development and pattern specification, while both ends of PC2 included terms related to morphogenesis and regionalization (Supplemental Figures 6C and 6D). The enrichment patterns suggested that the transcriptional response to RAR inhibition involved developmental programs that establish regional identity.

**Figure 6.**
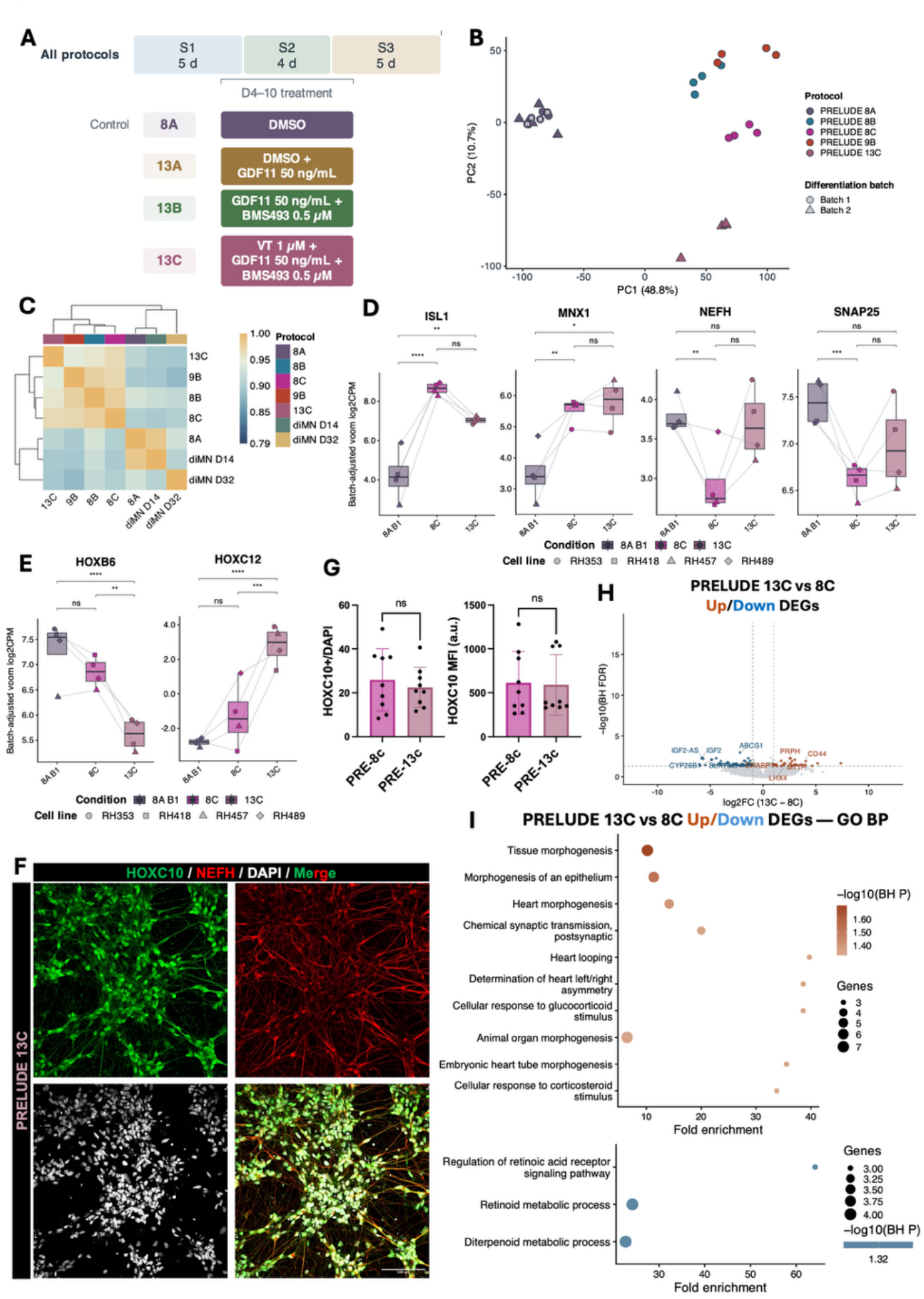
RAR inhibition refines HOX expression in PRELUDE motor neurons. **(A)** PRELUDE differentiation and treatment schedule. Stage 1 comprised five days of neural stem cell induction, stage 2 comprised four days of motor neuron progenitor induction, and stage 3 comprised five days of postmitotic motor neuron induction. Cultures received vehicle (8A), 50 ng/mL GDF11 (13A), GDF11 plus 0.5 µM BMS493 (13B), or GDF11 and BMS493 plus 1 µM valemetostat (VT, 13C) from day 4 to day 10 and were collected on day 14. **(B)** Principal component analysis of five PRELUDE protocols after adjustment for sequencing run, differentiation batch, and cell line. R marks libraries generated by resequencing the same 8A RNA. **(C)** Hierarchical clustering of Pearson correlations across 20,065 retained expression features using batch-adjusted protocol-mean voom log₂ CPM for the five PRELUDE protocols and day 14 and day 32 diMN-NB cultures. **(D and E)** Batch-adjusted voom log₂ counts per million (CPM) for motor neuron and neuronal markers (D) and *HOXB6* and *HOXC12* (E) in 8A, 8C, and 13C. The plotted 8A samples are from differentiation batch 1. Each point represents one iPSC line, and lines connect matched samples (n = 4 iPSC lines per protocol). Boxes show the median and interquartile range. Brackets mark comparisons from the integrated, batch-adjusted model (* adjusted *P* < 0.05, ** adjusted *P* < 0.01, *** adjusted *P* < 0.001, **** adjusted *P* < 0.0001). ns, not significant. **(F)** Representative day 14 image of 13C cultures stained for HOXC10 (green), NEFH detected with SMI32 (red), and DAPI (gray). Scale bar, 100 µm. **(G)** Percentage of DAPI-positive nuclei expressing HOXC10 and background-corrected mean nuclear HOXC10 fluorescence in 8C and 13C. Points represent imaging fields (nine fields per protocol from three iPSC lines). Bars show mean ± SD. Comparisons used two-sided unpaired *t* tests at the field level. ns, not significant. **(H)** Volcano plot of 13C versus 8C. Red and blue indicate upregulated and downregulated genes, respectively (Benjamini–Hochberg FDR < 0.05 and |log₂ fold change| ≥ 1). **(I)** Gene Ontology biological process enrichment for genes upregulated (top) or downregulated (bottom) in 13C relative to 8C. Dot size indicates the number of genes contributing to each term, and color indicates −log₁₀ of the adjusted *P* value.

Compared with vehicle, BMS493 alone significantly reduced the expression of rostral HOX genes, including *HOXA1*, *HOXA3*, *HOXB1*, and *HOXD4*, while increasing the expression of caudal HOX genes, including *HOXA9* and *HOXC9* (Supplemental Figure 7A and Table S5). Combining BMS493 with VT resulted in a stronger and broader induction of caudal HOX genes, with significantly higher expression of *HOXA9*, *HOXC9*, *HOXD9*, and *HOXC13* than with BMS493 alone (Table S5). *HOXC13* was also among the top ten feature genes identified for the combination (Supplemental Figure 6E). Importantly, this enhanced caudal HOX induction was accompanied by significantly reduced expression of *HOXA3*, *HOXD4*, and *HOXC6* relative to both vehicle and VT alone (Figure 5D). We next examined whether combined PRC2 and RAR inhibition affected motor neuron lineage marker expression. The combination significantly increased *ISL1* and *NKX6-1* expression relative to VT alone (Figure 5E) and increased *OLIG2* and *MNX1* expression relative to vehicle (Supplemental Figure 7B). Although BMS493 alone reduced *NEFH* expression relative to vehicle, *NEFH* expression in the combination group did not differ significantly from vehicle controls (Supplemental Figure 7B). Both *OLIG2* and *NEFH* expression were significantly higher with the combination than with BMS493 alone (Table S5). Consistent with these transcriptional changes, representative immunofluorescence images showed stronger OLIG2 staining and SMI32 immunoreactivity in cultures treated with VT and BMS493 than in cultures treated with BMS493 alone (Supplemental Figure 7C).

Among the developmental signaling genes examined, *FGF2* was reduced in both VT-containing conditions relative to vehicle, *FGF8* was higher in the combination than with VT alone, and *GDF11* remained elevated relative to vehicle in the combination (Supplemental Figure 7D). Across the broader panel, the combination retained changes observed with each drug alone. The combination retained the increase in *WNT4* and decrease in *WNT5A* observed with VT (Supplemental Figures 2A and 7E). BMS493 alone also reduced *WNT5A* expression, and both BMS493-containing conditions showed lower *WNT5B* expression relative to vehicle (Supplemental Figure 7E). Like WNT4 and WNT5A, WNT5B contributes to MMC specification^34^. Relative to vehicle, *FGF5* increased with VT and with the combination, *FGF13* decreased with BMS493 and with the combination, and *FGF14* was significantly higher only in the combination group (Supplemental Figure 7E). FGF13 and FGF14 are intracellular FGF homologs implicated in neuronal polarization and excitability, respectively^46,47^. This pattern echoed the global analyses, in which the combination clustered with VT alone but separated from it along the BMS493-associated PC2 (Figures 5B and 5C and Supplemental Figure 6B). Relative to VT alone, the combination upregulated 137 genes and downregulated 269 genes (Figure 5F). Compared with vehicle, VT alone and the combination shared 797 differentially expressed genes, while 486 genes met the differential expression criteria only in the combination-versus-vehicle comparison among the three treatment-versus-vehicle contrasts (Figure 5G and Supplemental Figures 8A–8C). Genes downregulated by adding BMS493 to VT were enriched for anterior–posterior pattern specification, regionalization, and other developmental processes, whereas upregulated genes included sets associated with regulation of neuron differentiation and vascular development (Figure 5H). VT continued to elicit a substantial response in the presence of BMS493, with 1,168 differentially expressed genes when the combination was compared directly with BMS493 alone (Supplemental Figure 8D).

**Figure 7.**
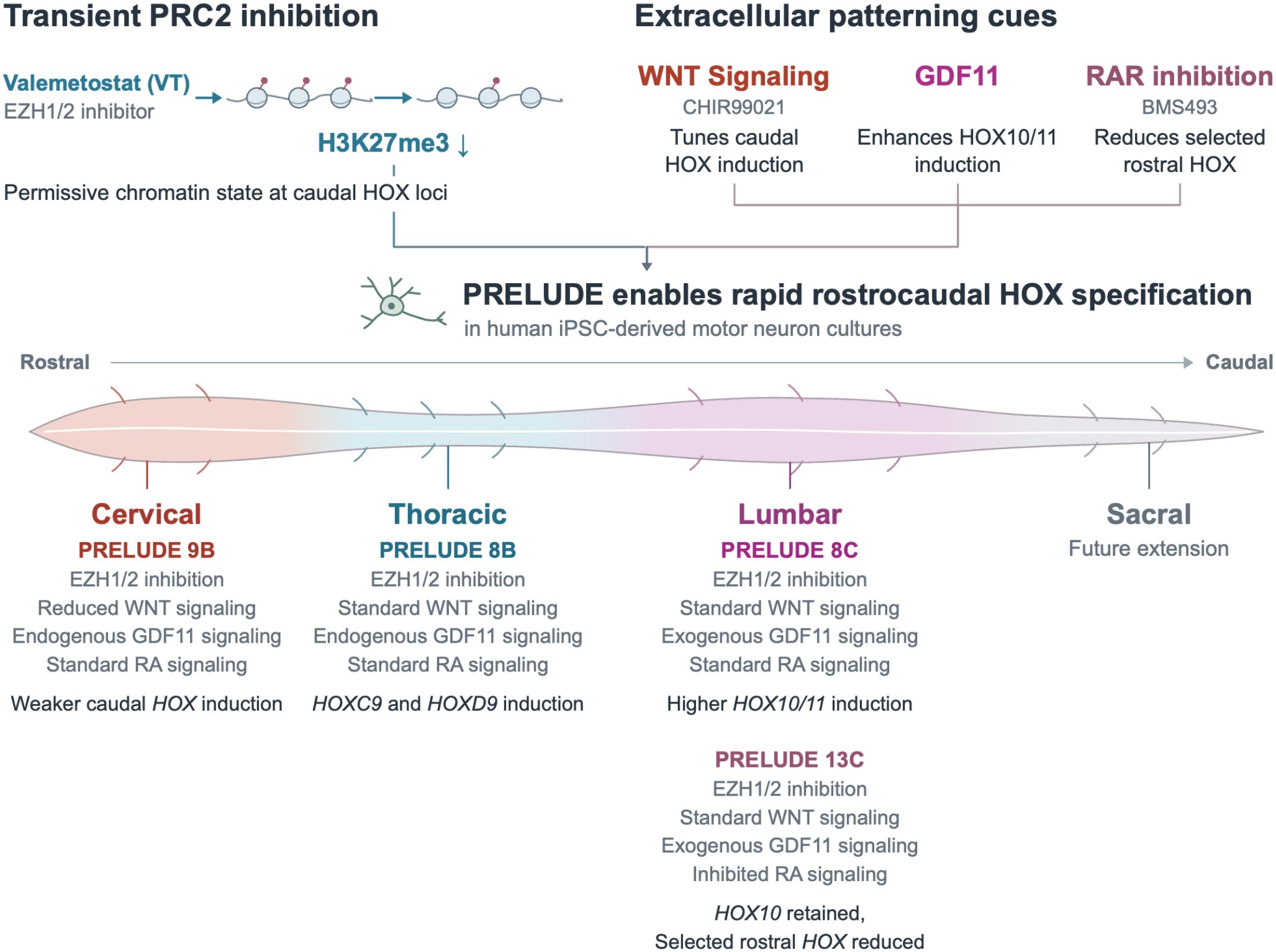
Summary model of rostrocaudal specification in PRELUDE. The upper schematic depicts the reduction in H3K27me3 after valemetostat treatment, the proposed permissive chromatin state at caudal HOX loci, and the effects of WNT, GDF11, and RAR modulation on HOX expression. The lower schematic shows cervical and thoracic candidates (9B and 8B, respectively), lumbar-associated profiles (8C and 13C), and sacral specification as a future extension.

To determine whether BMS493 altered the magnitude of the VT response, we compared the effect of VT in the presence and absence of BMS493. Among the 1,066 genes that responded to VT without BMS493, 21 showed a significant interaction (Supplemental Figure 8E, Table S10). For example, BMS493 strengthened the induction of *SEMA6D* by VT and attenuated VT-induced *HOXB6* expression (Supplemental Figure 8F). The attenuated *HOXB6* response paralleled the reductions in *HOXA3*, *HOXD4*, and *HOXC6* observed with the combination (Figure 5D). Together, these results show that RAR inhibition during days 7–12 reduced rostral HOX expression and modified individual VT responses while preserving selected caudal HOX responses and motor neuron lineage marker expression in VT-treated cultures.

### RAR inhibition refines HOX expression in PRELUDE motor neurons

Having found that RAR inhibition reduced rostral HOX expression in VT-treated cultures, we asked whether adding BMS493 to PRELUDE could further refine the HOX profile established by VT and GDF11. We compared the vehicle control 8A with GDF11 alone (13A), GDF11 plus BMS493 (13B), and VT plus GDF11 and BMS493 (13C). All treatments were applied from day 4 to day 10 within the 14-day PRELUDE schedule (Figure 6A). In the initial RT–qPCR screen across four iPSC lines, GDF11 alone (13A) produced no significant increase in any of the HOX genes tested, while GDF11 plus BMS493 (13B) increased only *HOXD10* relative to 8A. The broader caudal HOX response emerged only when the PRC2 inhibitor VT was included with GDF11 and BMS493 (13C), with increased expression of *HOXD9*, *HOXC10*, and *HOXD10* in nominal comparisons with 8A (Supplemental Figure 9A). We therefore profiled 13C and compared it with 8C to determine how adding RAR inhibition altered the transcriptional response to GDF11 and PRC2 inhibition.

We sequenced day 14 13C cultures alongside newly differentiated 8A controls from the same four iPSC lines and resequenced the original 8A RNAs to link the sequencing runs. After adjustment for sequencing run, differentiation batch, and cell line, PC1 (48.8% of variance) separated 8A from the four VT-containing protocols, while PC2 (10.7%) separated 13C from the other PRELUDE conditions (Figure 6B). Positive PC1 loadings were enriched for cilium- and microtubule-related processes, whereas negative PC2 loadings were enriched for sensory perception, neuropeptide signaling, and morphogenesis (Supplemental Figures 9B and 9C). Hierarchical clustering of the five PRELUDE conditions and day 14 and day 32 diMN-NB cultures placed 13C within the VT-containing PRELUDE group, with 8C showing the highest transcriptome-wide correlation with 13C (Pearson r = 0.965, Figure 6C). In the broader comparison, all four day 12 conditions from the RAR inhibition experiment, including BMS493 alone and VT plus BMS493, formed a separate branch from the PRELUDE conditions and both conventional diMN-NB time points, suggesting that differences in differentiation schedules and patterning cues contributed to the transcriptomic separation across experiments (Supplemental Figure 9D). We next examined whether 13C retained the motor neuron marker profile observed in 8C. Both protocols increased *ISL1* and *MNX1* expression relative to 8A, and none of the four markers examined in Figure 6D differed significantly between 13C and 8C. The broader marker panel showed higher *FOXP1* and *LHX1* and lower *LHX3* expression in 13C than in 8A, with smaller shifts in *FOXP1* and *LHX3* than in 8C (Supplemental Figure 10A). In the targeted HOX analysis, 13C showed lower *HOXB6* and higher *HOXC12* expression than both 8A and 8C (Figure 6E, Table S11). The reduction in *HOXB6* paralleled the attenuation of VT-induced *HOXB6* expression by BMS493 in the diMN experiment (Supplemental Figure 8F). Moreover, relative to 8A, 13C also showed significantly lower expression of *HOXB8*, *HOXB9*, and *HOXD1* (Supplemental Figures 10B and 10C). *HOXC8* and *HOXC9* were significantly elevated in 8C relative to 8A, with similar estimated increases in 13C that did not reach statistical significance (Supplemental Figure 10C). Both 8C and 13C retained significantly elevated *HOXA10*, *HOXC10*, and *HOXD10* expression relative to 8A (Supplemental Figures 10B and 10C).

Immunofluorescence showed nuclear HOXC10 staining and an NEFH-positive neurite network in 13C cultures (Figure 6F). The mean fraction of HOXC10-positive nuclei was 25.9% in 8C and 22.5% in 13C, compared with 0.9% in day 14 diMN-NB (Figures 4D and 6G). Neither the HOXC10-positive fraction nor mean nuclear HOXC10 fluorescence differed significantly between 8C and 13C (Figure 6G). This protein-level pattern paralleled the RNA-seq finding that *HOXC10* expression was elevated in both PRELUDE protocols relative to 8A (Supplemental Figure 10C). The two protocols also showed no significant differences in the fraction of ISL1-positive nuclei, mean nuclear ISL1 fluorescence, total NEFH-positive skeleton length, or integrated NEFH fluorescence per DAPI-positive nucleus (Supplemental Figure 11A). We also detected nuclear immunoreactivity for a second caudal HOX protein, HOXC9, in 13C cultures (Supplemental Figure 11B).

The direct comparison between 13C and 8C identified 98 differentially expressed genes, of which 33 were upregulated and 65 were downregulated in 13C (Figure 6H, Table S12). Upregulated genes were enriched for tissue morphogenesis and postsynaptic chemical synaptic transmission. Downregulated genes were enriched for regulation of RAR signaling and retinoid metabolism, with overlapping contributions from *CYP26A1*, *CYP26B1*, and *DHRS3* (Figure 6I). The lower expression of *CYP26A1* and *DHRS3* in 13C accords with prior evidence that both genes respond to RA exposure in embryonic neural crest cells^48^. Relative to diMN-NB D14 and 8A, 13C differed by 2,405 and 2,968 genes, respectively (Supplemental Figure 11C). Of the genes that differed from diMN-NB D14, 1,773 were shared by 8C and 13C, including 1,627 that did not meet differential expression criteria in the 8A comparison (Supplemental Figure 11D). Genes upregulated in 13C relative to either control were enriched for cilium- and microtubule-related processes (Supplemental Figures 11E and 11F), echoing the enrichment observed for 8C relative to diMN-NB D14 (Figure 4G). Together, these findings show that adding RAR inhibition to PRELUDE with VT and GDF11 refined selected elements of the HOX profile while retaining key features of motor neuron differentiation by day 14.

## Discussion

PRELUDE incorporates transient PRC2 inhibition into morphogen-directed differentiation to specify caudal spinal identities within a 14-day monolayer protocol. Previous studies established that timed exposure to WNT, FGF, GDF11, and retinoic acid (RA) can regulate HOX expression in human pluripotent stem cell-derived axial progenitors. These approaches yielded regionally patterned neuroectoderm and thoracic motor neurons, and Mouilleau et al. obtained HOXC10-positive motor neurons by day 14 using an embryoid body-based system^1,8,49^. More recent studies have extended lumbar patterning to spinal cord organoids and regional motor neuron cultures^27,50^. The contribution of PRELUDE is to introduce a transient chromatin perturbation into a short monolayer schedule, within which extracellular cues can still be varied to refine rostrocaudal identity. At day 14, PRELUDE 13C retained induction of lumbar-associated HOX10 genes while reducing selected rostral HOX transcripts, including HOXB6, thereby refining the rostrocaudal HOX profile in adherent monolayer culture (Figure 6E and Supplemental Figures 10B and 10C). Importantly, PRELUDE substantially reduces the time and reagents spent in the diMN and other monolayer protocols, factors that may contribute to confounding technical and biological variability.

This approach builds on evidence that developmental signals act on HOX loci whose transcriptional competence changes during differentiation. In mouse embryos, sequential Hox activation is accompanied by changes in chromatin state, and WNT-responsive enhancers help initiate transcription at the 3′ end of the HoxA cluster^13,51^. In mouse stem cell-derived motor neurons, disrupting chromatin boundaries or partially impairing PRC2 permits expression of more caudal Hox genes under cervical patterning conditions^16,52^. On the other hand, WNT signaling establishes spinal cord identity through CDX-dependent chromatin remodeling before neural identity is acquired^53^. Altogether, our data support a model in which transient PRC2 inhibition configures an appropriate chromatin state at caudal HOX loci, modulating gene expression responses to extracellular patterning cues (Figure 7). Transient EZH2 inhibition in human cortical progenitors has also been shown to accelerate the subsequent acquisition of neuronal maturation features^54^. The distinction between establishment and maintenance is also relevant here. In mouse embryos, segmental Hox expression in motor neurons was preserved after genetic loss of PRC2 in the models examined^55^. Disrupting PHC2-dependent PRC1 assemblies at progenitor or postmitotic stages derepressed caudal Hox genes in motor neurons^56^. Stage-resolved chromatin profiling would help determine when human cells acquire this responsiveness and how it relates to changes in endogenous patterning signals.

An important feature of the lumbar-associated profile in PRELUDE is the combination of stronger posterior HOX expression and lower expression of selected anterior HOX genes. GDF11 strengthened the HOX10 program, and adding RAR inhibition to valemetostat and GDF11 retained that program while further refining the balance of anterior and posterior transcripts. This produces a clearer lumbar-associated profile at the culture level. It also extends developmental observations that FGFs, GDF11, and retinoids converge to establish and refine Hox-c expression^14^. GDF11 also promotes progenitor cell-cycle exit during mouse spinal neurogenesis^57^, raising the possibility that it contributes to differentiation timing as well as regional patterning in PRELUDE. Retinoid availability can influence motor column and pool identity as well as axial patterning, as shown in retinoid-independent human motor neurogenesis and in studies of digit-innervating motor neurons^17,18^. Assessing HOX expression alongside columnar markers is therefore particularly informative, given the role of FOXP1 in translating the HOX code into subtype identity and connectivity^4^.

The 14-day endpoint captures early regional specification. In conventional diMN-NB cultures, the higher pan-neuronal and lower progenitor marker scores at day 32 illustrate the additional maturation that occurs with extended culture (Figure 3G). It will be important to determine whether PRELUDE cultures retain their regional profiles during this later phase and how their activity develops. Longitudinal multielectrode array recordings could track the emergence of firing and network activity, and motor neuron–muscle co-cultures could test functional neuromuscular transmission. Bulk RNA sequencing leaves open how changes in HOX and lineage markers are distributed across individual cells. A shift in a culture-level signature can reflect changes in cell composition, gene expression within a lineage, or both. This distinction matters because the developing human spinal cord shows cell type-specific and dorsoventrally restricted HOX expression, including for several *HOXB* genes^9^. Single-cell profiling against human developmental reference atlases would help establish which HOX genes coexist within individual motor neurons and identify how progenitors, interneurons, and other lineages respond to PRC2 inhibition^35,58^.

The interneuron-associated changes raise the question of whether PRELUDE patterns multiple components of a spinal circuit in parallel. V2a-associated markers were lower across the valemetostat-containing conditions, and the *EN1* score was higher in both 8C and 9B relative to day 14 diMN-NB. The distinct caudal HOX responses in 8C and 9B suggest that these interneuron-associated changes can be partly separated from the culture-wide HOX shift (Supplemental Figure 3E and Figure 4). In vivo, V1 inhibitory interneurons acquire Hox-dependent segmental identities, and V2a interneuron subtypes differ along the spinal axis in ways relevant to forelimb and hindlimb control^59,60^. Stem cell studies also show that developmental cues can change the yield of human V2a interneurons and the subtype composition of mouse V1 cultures^61,62^. These findings provide a basis for testing whether interneurons and motor neurons acquire coordinated rostrocaudal identities in PRELUDE, and whether PRC2 inhibition influences interneuron differentiation, maturation, or contribution to local circuits.

The current PRELUDE conditions provide starting points for extending the framework across spinal levels. The induction of HOXC9 in 8B, together with its lower HOXC10 expression relative to 8C, makes 8B a starting point for developing a thoracic-biased variant. Reducing CHIR99021 in 9B attenuated the induction of several caudal HOX genes, suggesting that further adjustment of WNT signaling could support cervical-biased patterning. HOXD9 expression nevertheless remained elevated relative to 8A. Together with the lumbar-associated profile of 13C, these branches could support a common differentiation framework spanning cervical, thoracic, and lumbar levels, with sacral specification as a further extension (Figure 7). In summary, our accelerated monolayer protocol produces distinct rostrocaudal segmental motor neuron identities signified by defined, combinatorial profiles of HOX genes and other developmental markers. PRELUDE thus provides a tractable framework for refining regional motor neuron differentiation and investigating how rostrocaudal identity influences motor neuron development and vulnerability in disease.

## Methods

### Human iPSC lines and maintenance

Four human induced pluripotent stem cell (iPSC) lines, RH353, RH418, RH457, and RH489, were used in this study. Cell-line and donor information is provided in Table S1. Human iPSCs were maintained on tissue culture plates coated with growth factor-reduced Matrigel (Corning, 354230) in mTeSR Plus medium (STEMCELL Technologies, 100-0276) at 37°C in a humidified atmosphere containing 5% CO₂. Cultures were passaged using Versene (Gibco, 15040066) at approximately 75–85% confluence and routinely reseeded at a 1:10 split ratio.

### Conventional diMN-NB differentiation

Conventional directed motor neuron cultures (diMN-NB) were generated using a three-stage adherent differentiation protocol adapted from previously described methods^50,63^. Human iPSCs were dissociated with Accutase (STEMCELL Technologies, 07920) and seeded at 2 × 10⁵ cells per well on Matrigel-coated six-well plates in mTeSR Plus supplemented with 10 µM Y-27632 (Selleckchem, S1049). After 24 h, differentiation was initiated by replacing the maintenance medium with stage 1 medium (day 0). For neural induction, stage 1 medium consisted of 47.5% Neurobasal (Gibco, 21103049), 47.5% DMEM/F12 (Gibco, 11320033), 1% non-essential amino acids (Gibco, 11140050), 2% B27 supplement with vitamin A (Gibco, 17504044), 1% N2 supplement (Gibco, 17502048), and 1% antibiotic-antimycotic (Gibco, 15240062). The medium was supplemented with 0.2 µM LDN193189 (Bio-Techne, 6053), 3 µM CHIR99021 (Cayman Chemical, 13122), and 10 µM SB431542 (Cayman Chemical, 13031). Fresh stage 1 medium was supplied daily from day 0 to day 5. For motor neuron progenitor induction, cells were dissociated with Accutase on day 6 and replated at 7.5 × 10⁵ cells per well on Matrigel-coated six-well plates. Stage 2 medium contained the same basal formulation and concentrations of LDN193189, CHIR99021, and SB431542 as stage 1 medium, together with 0.1 µM all-trans retinoic acid (Stemgent, 04-0021) and 1 µM SAG (Cayman Chemical, 11914). Y-27632 (10 µM) was included during replating and withdrawn on day 7. Approximately 75% of the medium was replaced on days 9 and 11. Postmitotic motor neuron differentiation was initiated on day 12. Stage 3 medium comprised 47.5% IMDM, 47.5% F12, 1% non-essential amino acids, 2% B27 supplement with vitamin A, 1% N2 supplement, and 1% antibiotic-antimycotic. Stage 3 supplements included 0.1 µM SAG, 0.5 µM all-trans retinoic acid, 0.1 µM dibutyryl-cAMP (STEMCELL Technologies, 73884), 0.1 µM Compound E (Millipore, 565790), 2.5 µM DAPT (Sigma-Aldrich, D5942), 200 ng/mL ascorbic acid (Sigma-Aldrich, A4403), 10 ng/mL BDNF (PeproTech, 450-02), and 10 ng/mL GDNF (PeproTech, 450-10). Approximately 75% of the medium was replaced every other day through day 30 in cultures maintained to day 32. Cultures were maintained as adherent monolayers. Samples were collected on day 12 for the inhibitor experiments and on days 14 and 32 for comparison with PRELUDE cultures.

### Pharmacological treatments in day-12 diMN-NB cultures

For the PRC2 inhibitor screen (Figure 1), diMN-NB cultures received 1 µM valemetostat (VT, DS-3201, Selleckchem, S8926), 1 µM tazemetostat (TT, MedChemExpress, HY-13803), 1 µM A-395 (MedChemExpress, HY-101512), or DMSO vehicle for five days before day-12 collection. For the factorial PRC2 and retinoic acid receptor inhibition experiment (Figures 2, 3A–3C, and 5), cultures received DMSO, 1 µM VT, 0.5 µM BMS493 (MedChemExpress, HY-108529), or 1 µM VT plus 0.5 µM BMS493 from day 7 to day 12. All four groups received stage 2 medium with the same concentrations of all-trans retinoic acid and B27 supplement with vitamin A.

### PRELUDE differentiation

PRELUDE cultures were differentiated using the diMN-NB stage-specific media and seeding and replating densities, with a shortened schedule. Neural induction lasted five days (days 0–4), motor neuron progenitor induction lasted four days (days 5–8), and postmitotic motor neuron differentiation lasted five days (days 9–13). Cells were replated at the transition to stage 2 on day 5 and switched to stage 3 medium on day 9. Medium replacement followed the stage-relative schedule used for diMN-NB. Cultures were collected on day 14. Recombinant GDF11 (PeproTech, Fisher Scientific, 1201150UG) was added at 50 ng/mL to the indicated treatment groups. Treatments are summarized below.

| **Condition** | **Treatment from day 4 to day 10** | **CHIR99021 during stages 1 and 2** |
|---|---|---|
| 8A | DMSO vehicle | 3 µM |
| 8B | 1 µM VT | 3 µM |
| 8C | 1 µM VT + 50 ng/mL GDF11 | 3 µM |
| 9B | 1 µM VT | 1.5 µM |
| 13A | 50 ng/mL GDF11 | 3 µM |
| 13B | 50 ng/mL GDF11 + 0.5 µM BMS493 | 3 µM |
| 13C | 50 ng/mL GDF11 + 0.5 µM BMS493 + 1 µM VT | 3 µM |

### RNA isolation and RT–qPCR

Total RNA was isolated using the RNeasy Mini Kit (Qiagen, 74104) with on-column DNase digestion (Qiagen, 79256). RNA concentration and purity were assessed using a NanoDrop One spectrophotometer. First-strand cDNA was synthesized using the ProtoScript II First Strand cDNA Synthesis Kit (New England Biolabs, E6560L). Quantitative PCR was performed in technical triplicate with SYBR Green chemistry (Applied Biosystems, 4309155) on a Bio-Rad CFX384 Real-Time PCR Detection System for 40 amplification cycles. Primer sequences are listed in Table S2. Target gene expression was normalized to *GAPDH* and calculated as 2^(−Δ*Ct*) where Δ*C_t_* is the difference between the target and reference gene cycle thresholds. Each plotted point represents one iPSC line. Day-12 inhibitor comparisons were assessed by ordinary one-way ANOVA followed by Tukey’s multiple-comparisons test (Figure 1C). For the day-14 screen, ordinary one-way ANOVA was followed by Fisher’s least significant difference (LSD) test to compare each treatment condition (13A, 13B, and 13C) with vehicle-treated 8A cultures (Supplemental Figure 9A).

### Western blotting

Day-12 diMN-NB cultures from RH418 and RH489 were lysed in RIPA buffer supplemented with a protease inhibitor cocktail (Roche). Cell lysates were sonicated, and total protein concentration was determined by BCA assay. Lysates were mixed 1:1 with 2× Laemmli sample buffer (Bio-Rad, 1610737EDU) containing 5% β-mercaptoethanol. For each sample, 10 µg of total protein in a final volume of 20 µL was loaded per lane and separated on a 10% SDS–polyacrylamide gel. Proteins were transferred to nitrocellulose membranes (Bio-Rad, 1704158) using a Trans-Blot Turbo Transfer System (Bio-Rad). Membranes were stained with Ponceau to visualize transferred proteins and blocked with Intercept Blocking Buffer (LI-COR). Membranes were incubated overnight at 4°C with gentle agitation in primary antibodies diluted 1:1,000 in TBS-T containing 0.1% Tween 20. Primary antibodies were directed against H3K27me3 (Active Motif, 39155), total histone H3 (Active Motif, 39064), EZH1 (Proteintech, 20852-1-AP), EZH2 (Proteintech, 84824-2-RR), and β-actin (Cell Signaling Technology, 4970S). Membranes were washed three times in TBS-T for 5 min per wash and incubated for 2 h with the appropriate HRP-conjugated secondary antibody at 1:10,000 in TBS-T (Cell Signaling Technology, 7076P2 for mouse IgG or 7074P2 for rabbit IgG). Antibodies used for WB are listed in Table S3. After three additional 5-min washes, blots were developed with Clarity Western ECL Substrate (Bio-Rad, 1705061) and imaged using a Bio-Rad ChemiDoc system.

Band intensities were measured in Fiji using fixed-size rectangular regions of interest. The integrated density measured in an empty region of equal size was subtracted from each band measurement. H3K27me3 intensity was normalized to total histone H3, and EZH1 and EZH2 intensities were normalized to β-actin. Normalized intensities were compared by ordinary one-way ANOVA followed by Dunnett’s multiple-comparisons test against DMSO (Figure 1B).

### Immunofluorescence staining and microscopy

Cultures were fixed in 4% paraformaldehyde for 15 min at room temperature and washed three times with PBS. Cells were permeabilized in 0.3% PBST and blocked with 5% normal donkey serum in 0.1% PBST. Primary antibodies were diluted in blocking solution and incubated overnight at 4°C. After washing, fluorophore-conjugated secondary antibodies were applied for 1 h at room temperature in the dark. Antibodies used for IF are listed in Table S3. Nuclei were counterstained with DAPI. Images were acquired using a Nikon AX R confocal microscope with NSPARC detection, with acquisition settings held constant across conditions within each experiment.

### Quantification of nuclear markers and NEFH-positive networks

For day-14 nuclear marker quantification, DAPI-positive nuclei were segmented by background correction, thresholding, and watershed separation. Objects intersecting the field boundary or outside the specified nuclear area range (15–280 µm²) were discarded. Marker fluorescence was measured within eroded nuclear masks and corrected by subtracting the median intensity of a local extranuclear background ring. Positivity was classified using an acquisition-level cutoff derived from a two-component Gaussian mixture model fitted to background-normalized nuclear contrast. The cutoff corresponded to a posterior probability of 0.80 for the higher-contrast component for HOXC10 and 0.50 for ISL1. For each field, the positive fraction was calculated relative to all retained DAPI-positive nuclei. Mean nuclear fluorescence was calculated across all retained nuclei in that field.

Day-14 SMI32 images were background-corrected and segmented in Fiji. A Triangle threshold was calculated from pooled fields for each iPSC line and applied across conditions within that line. Segmented masks were skeletonized, terminal branches shorter than 3 µm were pruned, and total skeleton length was calculated from calibrated graph edge lengths. Background-corrected fluorescence was integrated within the segmented SMI32-positive mask and divided by the number of retained DAPI-positive nuclei in the same field. Day-14 imaging measurements were compared using two-sided unpaired t tests at the field level (Figures 4D and 6G and Supplemental Figures 5B and 11A). Day-12 NEFH (SMI32) images were median-filtered (1 pixel), background-subtracted using a 25 µm rolling ball, and Gaussian-smoothed (σ = 1 pixel) in Fiji. A common Triangle threshold was applied to DMSO and VT images within each iPSC line. Binary masks were skeletonized, and terminal segments shorter than 3 µm were pruned. Measurements included NEFH-positive area as a percentage of the field, background-corrected whole-field integrated fluorescence per DAPI-positive nucleus, total skeleton length, and junctions per mm of skeleton. Measurements from all fields were averaged within each iPSC line and condition, and the resulting cell-line means were compared using two-sided unpaired *t* tests (three lines per condition).

### Bulk RNA sequencing and preprocessing

RNA samples were submitted to Plasmidsaurus for bulk RNA sequencing. The first sequencing run contained 40 libraries, comprising 16 day-12 diMN-NB libraries and 24 libraries from PRELUDE and its diMN-NB comparators. The second run contained four newly differentiated 8A controls, four 13C samples, and four resequenced aliquots of the original 8A RNAs. The resequenced aliquots linked the sequencing runs and were modeled as repeated measurements of their original RNA samples (Table S4). Reads were processed using fastp v0.24.0 with poly-X and 3′ quality trimming, a minimum Phred quality score of 15, and a minimum retained length of 25 bp. Read quality was assessed using FastQC v0.12.1. Filtered reads were aligned to the human reference genome GRCh38.p14 (GCA_000001405.29) using STAR v2.7.11b and coordinate-sorted using samtools v1.21. PCR duplicates were removed using UMIcollapse v1.1.0. Strand-specific gene counts were generated using featureCounts v2.1.1 and the Ensembl GTF annotation, grouping exon and 3′ untranslated region features by gene identifier. Fractional assignments were retained for multimapping reads and reads overlapping multiple features.

### RNA-seq normalization and differential expression

RNA-seq data were analyzed in R v4.6.0 using edgeR v4.10.1 and limma v3.68.3. Genes with trimmed mean of M values (TMM)-adjusted counts per million (CPM) greater than 1 in at least three samples were retained. TMM normalization factors were recalculated after filtering, and voom was used to estimate log₂ CPM values and observation-level precision weights.

Pairwise differential expression was assessed using weighted linear models with condition and iPSC line as fixed effects, followed by empirical Bayes moderation. Benjamini–Hochberg correction was applied across all tested genes within each contrast. Differentially expressed genes met both criteria of false discovery rate (FDR) < 0.05 and absolute log₂ fold change ≥ 1. For targeted HOX and neural lineage analyses, correction was applied jointly across the retained genes and comparisons in each panel-specific testing family.

For integrated PRELUDE analyses, the expression filter was evaluated across unique biological RNAs. Models included iPSC line, protocol, differentiation batch, and sequencing run. Libraries derived from the same RNA were assigned to a shared block, with within-RNA correlation estimated using duplicateCorrelation. Differential expression was tested on the jointly normalized voom expression values and precision weights, with the batch factors included in the model. The single-run PRELUDE model was used for the differential expression analyses underlying Figure 4E–G and Supplemental Figure 5C–I. The integrated model was used for the corresponding analyses underlying Figure 6H–I and Supplemental Figure 11C–F. In the day-12 factorial experiment, the VT-by-BMS493 interaction was estimated as the effect of VT in the presence of BMS493 minus the effect of VT in its absence. The interaction was assessed at genome-wide BH FDR < 0.05. Venn and UpSet plots summarized the overlap of differentially expressed genes across the indicated contrasts.

### Principal component analysis, correlation, and marker scores

Principal component analysis (PCA) was performed on gene-centered voom log₂ CPM values without scaling genes to unit variance. For integrated PRELUDE visualization, sequencing-run and differentiation-batch effects were removed while preserving protocol effects. Cell-line effects were additionally removed for the five-protocol PCA. Pearson correlations were calculated across retained genes at the sample and condition-mean levels. Hierarchical clustering used average linkage with a distance of 1-r. Condition-associated marker genes were identified by comparing each condition with the equally weighted mean of the remaining conditions in the cell-line-adjusted model. Up to ten genes with positive log₂ fold changes and BH FDR < 0.05 were selected per condition by descending fold change. In marker dot plots, dot area represented mean linear TMM-normalized CPM, and color represented the gene-wise z score of condition-mean voom log₂ CPM. Heatmap z scores were calculated across the full set of conditions in the corresponding dataset before plotting selected columns.

Marker gene sets were curated with reference to human and mouse spinal cord atlases^35–39^ and studies of motor neuron differentiation, neural progenitors, and ventral interneuron identity^40–43^. The complete marker lists and their expression-filter status are provided with the analysis code. For lineage marker scores, retained genes were ranked within each sample by voom log₂ CPM. Each marker score was the mean expression percentile of the retained genes in that panel. Scores were compared with day-14 diMN-NB using two-sided paired *t* tests matched by iPSC line. BH correction was applied jointly across the 19 scores and five control comparisons.

### Gene Ontology enrichment

Gene Ontology over-representation analysis was performed using clusterProfiler v4.20.0. Upregulated and downregulated gene sets were analyzed separately. For PCA loadings, up to 250 genes with the strongest loadings were selected separately for each direction of each principal component. Ensembl identifiers were mapped to Entrez identifiers using org.Hs.eg.db. The background comprised all genes tested in the corresponding differential expression analysis or included in the corresponding PCA, restricted to genes annotated in the ontology being tested. Terms represented by 10–500 background genes were assessed. BH correction was applied within each analysis, direction, and ontology, and terms with adjusted *P* < 0.05 were considered enriched.

### Software and algorithms

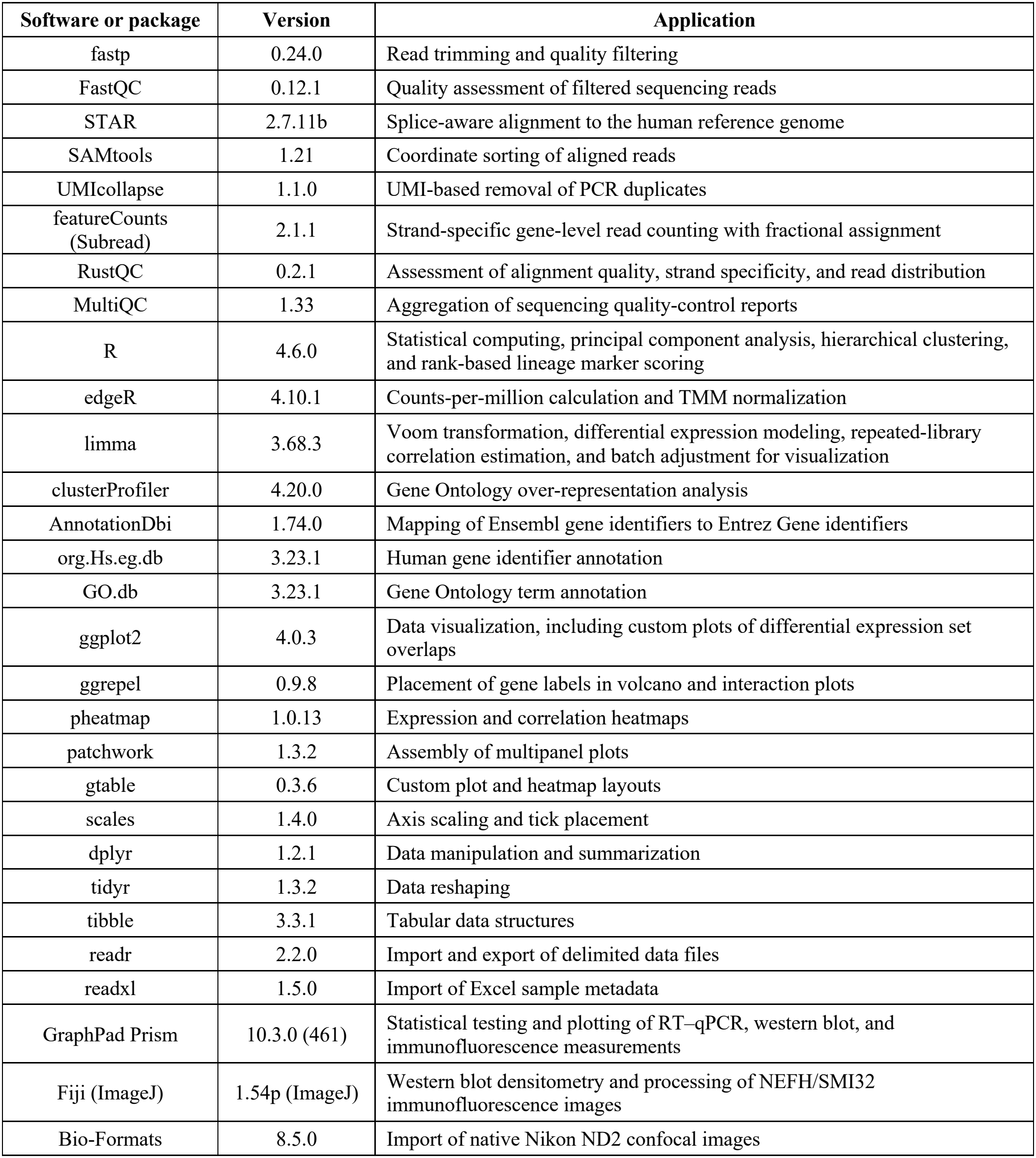
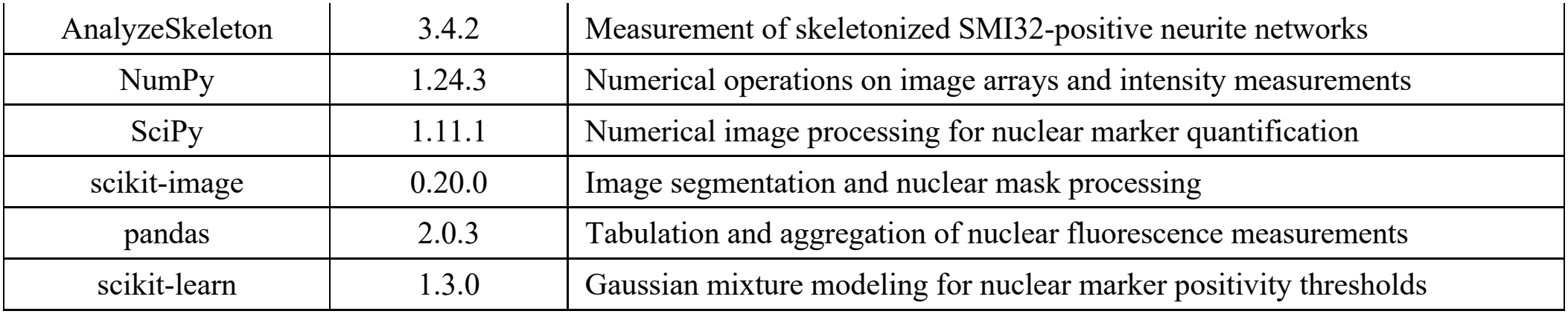

| **Software or package** | **Version** | **Application** |
|---|---|---|
| fastp | 0.24.0 | Read trimming and quality filtering |
| FastQC | 0.12.1 | Quality assessment of filtered sequencing reads |
| STAR | 2.7.11b | Splice-aware alignment to the human reference genome |
| SAMtools | 1.21 | Coordinate sorting of aligned reads |
| UMIcollapse | 1.1.0 | UMI-based removal of PCR duplicates |
| featureCounts (Subread) | 2.1.1 | Strand-specific gene-level read counting with fractional assignment |
| RustQC | 0.2.1 | Assessment of alignment quality, strand specificity, and read distribution |
| MultiQC | 1.33 | Aggregation of sequencing quality-control reports |
| R | 4.6.0 | Statistical computing, principal component analysis, hierarchical clustering, and rank-based lineage marker scoring |
| edgeR | 4.10.1 | Counts-per-million calculation and TMM normalization |
| limma | 3.68.3 | Voom transformation, differential expression modeling, repeated-library correlation estimation, and batch adjustment for visualization |
| clusterProfiler | 4.20.0 | Gene Ontology over-representation analysis |
| AnnotationDbi | 1.74.0 | Mapping of Ensembl gene identifiers to Entrez Gene identifiers |
| org.Hs.eg.db | 3.23.1 | Human gene identifier annotation |
| GO.db | 3.23.1 | Gene Ontology term annotation |
| ggplot2 | 4.0.3 | Data visualization, including custom plots of differential expression set overlaps |
| ggrepel | 0.9.8 | Placement of gene labels in volcano and interaction plots |
| pheatmap | 1.0.13 | Expression and correlation heatmaps |
| patchwork | 1.3.2 | Assembly of multipanel plots |
| gtable | 0.3.6 | Custom plot and heatmap layouts |
| scales | 1.4.0 | Axis scaling and tick placement |
| dplyr | 1.2.1 | Data manipulation and summarization |
| tidyr | 1.3.2 | Data reshaping |
| tibble | 3.3.1 | Tabular data structures |
| readr | 2.2.0 | Import and export of delimited data files |
| readxl | 1.5.0 | Import of Excel sample metadata |
| GraphPad Prism | 10.3.0 (461) | Statistical testing and plotting of RT–qPCR, western blot, and immunofluorescence measurements |
| Fiji (ImageJ) | 1.54p (ImageJ) | Western blot densitometry and processing of NEFH/SMI32 immunofluorescence images |
| Bio-Formats | 8.5.0 | Import of native Nikon ND2 confocal images |
| AnalyzeSkeleton | 3.4.2 | Measurement of skeletonized SMI32-positive neurite networks |
| NumPy | 1.24.3 | Numerical operations on image arrays and intensity measurements |
| SciPy | 1.11.1 | Numerical image processing for nuclear marker quantification |
| scikit-image | 0.20.0 | Image segmentation and nuclear mask processing |
| pandas | 2.0.3 | Tabulation and aggregation of nuclear fluorescence measurements |
| scikit-learn | 1.3.0 | Gaussian mixture modeling for nuclear marker positivity thresholds |

## Acknowledgments

We thank the Cedars-Sinai Biomanufacturing Center (https://csbiomfg.com) for providing the human induced pluripotent stem cell lines used in this study. We thank the Cedars-Sinai Health Sciences University Biobank and Research Pathology Resource Core for assistance with imaging.

## Disclosure of AI-assisted tools

AI-assisted tools were used under author supervision for language refinement and to assist with the development, debugging, and organization of analysis code. The authors reviewed the resulting text and code and take full responsibility for the analyses and conclusions reported in this study.

## Author contributions

K.N. and R.H. conceived and designed the study. K.N., B.Z., B.K.S., A.Z.S., V.C.J., I.T., S.G. and W.K. performed the experiments and collected the data. K.N., B.Z., A.Z.S., and V.C.J. performed the data analysis, prepared the figures, and drafted the manuscript. R.H. supervised the study. All authors reviewed and approved the final manuscript.

## Resource availability

### Lead contact

Requests for further information, resources, or reagents should be directed to the lead contact, Ritchie Ho.

### Data and code availability

Bulk RNA-seq data, processed gene-count matrices, and associated sample metadata will be made available through the NCBI Gene Expression Omnibus under accession number GSE359121. Code used for RNA-seq analysis and figure generation is available at https://github.com/ningken14/PRELUDE-RNAseq.

## References

1 Lippmann, E. S. et al. Deterministic HOX Patterning in Human Pluripotent Stem Cell-Derived Neuroectoderm. Stem Cell Reports 4, 632–644 (2015). 10.1016/j.stemcr.2015.02.018

2 Philippidou, P. & Dasen, J. S. Hox genes: choreographers in neural development, architects of circuit organization. Neuron 80, 12–34 (2013). 10.1016/j.neuron.2013.09.020

3 Jung, H. et al. Global control of motor neuron topography mediated by the repressive actions of a single hox gene. Neuron 67, 781–796 (2010). 10.1016/j.neuron.2010.08.008

4 Dasen, J. S., De Camilli, A., Wang, B., Tucker, P. W. & Jessell, T. M. Hox repertoires for motor neuron diversity and connectivity gated by a single accessory factor, FoxP1. Cell 134, 304–316 (2008). 10.1016/j.cell.2008.06.019

5 Adams, K. L., Rousso, D. L., Umbach, J. A. & Novitch, B. G. Foxp1-mediated programming of limb-innervating motor neurons from mouse and human embryonic stem cells. Nat Commun 6, 6778 (2015). 10.1038/ncomms7778

6 Rousso, D. L., Gaber, Z. B., Wellik, D., Morrisey, E. E. & Novitch, B. G. Coordinated actions of the forkhead protein Foxp1 and Hox proteins in the columnar organization of spinal motor neurons. Neuron 59, 226–240 (2008). 10.1016/j.neuron.2008.06.025

7 Miller, A. & Dasen, J. S. Establishing and maintaining Hox profiles during spinal cord development. Semin Cell Dev Biol 152-153, 44–57 (2024). 10.1016/j.semcdb.2023.03.014

8 Mouilleau, V. et al. Dynamic extrinsic pacing of the HOX clock in human axial progenitors controls motor neuron subtype specification. Development 148 (2021). 10.1242/dev.194514

9 Lawrence, J. E. G. et al. HOX gene expression in the developing human spine. Nat Commun 15, 10023 (2024). 10.1038/s41467-024-54187-0

10 Cooper, F. et al. Notch signalling influences cell fate decisions and HOX gene induction in axial progenitors. Development 151 (2024). 10.1242/dev.202098

11 Gouti, M. et al. In vitro generation of neuromesodermal progenitors reveals distinct roles for wnt signalling in the specification of spinal cord and paraxial mesoderm identity. PLoS Biol 12, e1001937 (2014). 10.1371/journal.pbio.1001937

12 Maury, Y. et al. Combinatorial analysis of developmental cues efficiently converts human pluripotent stem cells into multiple neuronal subtypes. Nature Biotechnology 33, 89–96 (2015). 10.1038/nbt.3049

13 Neijts, R. et al. Polarized regulatory landscape and Wnt responsiveness underlie Hox activation in embryos. Genes Dev 30, 1937–1942 (2016). 10.1101/gad.285767.116

14 Liu, J. P., Laufer, E. & Jessell, T. M. Assigning the positional identity of spinal motor neurons: rostrocaudal patterning of Hox-c expression by FGFs, Gdf11, and retinoids. Neuron 32, 997–1012 (2001). 10.1016/s0896-6273(01)00544-x

15 Diez Del Corral, R. & Morales, A. V. The Multiple Roles of FGF Signaling in the Developing Spinal Cord. Front Cell Dev Biol 5, 58 (2017). 10.3389/fcell.2017.00058

16 Mazzoni, E. O. et al. Saltatory remodeling of Hox chromatin in response to rostrocaudal patterning signals. Nat Neurosci 16, 1191–1198 (2013). 10.1038/nn.3490

17 Patani, R. et al. Retinoid-independent motor neurogenesis from human embryonic stem cells reveals a medial columnar ground state. Nat Commun 2, 214 (2011). 10.1038/ncomms1216

18 Mendelsohn, A. I., Dasen, J. S. & Jessell, T. M. Divergent Hox Coding and Evasion of Retinoid Signaling Specifies Motor Neurons Innervating Digit Muscles. Neuron 93, 792–805 e794 (2017). 10.1016/j.neuron.2017.01.017

19 Pinglay, S. et al. Synthetic regulatory reconstitution reveals principles of mammalian Hox cluster regulation. Science 377, eabk2820 (2022). 10.1126/science.abk2820

20 Gentile, C. et al. PRC2-Associated Chromatin Contacts in the Developing Limb Reveal a Possible Mechanism for the Atypical Role of PRC2 in HoxA Gene Expression. Dev Cell 50, 184–196 e184 (2019). 10.1016/j.devcel.2019.05.021

21 Margueron, R. & Reinberg, D. The Polycomb complex PRC2 and its mark in life. Nature 469, 343–349 (2011). 10.1038/nature09784

22 Margueron, R. et al. Ezh1 and Ezh2 Maintain Repressive Chromatin through Different Mechanisms. Mol Cell 32, 503–518 (2008). 10.1016/j.molcel.2008.11.004

23 Mora, A. et al. Variational autoencoding of gene landscapes during mouse CNS development uncovers layered roles of Polycomb Repressor Complex 2. Nucleic Acids Res 50, 1280–1296 (2022). 10.1093/nar/gkac006

24 Wang, J., Mager, J., Schnedier, E. & Magnuson, T. The mouse PcG gene eed is required for Hox gene repression and extraembryonic development. Mamm Genome 13, 493–503 (2002). 10.1007/s00335-002-2182-7

25 Mocavini, I. et al. The PRC2-associated factor EPOP is required for Hox gene regulation during axial development in mice. Dev Biol 527, 250–259 (2025). 10.1016/j.ydbio.2025.08.014

26 Yamagishi, M. et al. Targeting Excessive EZH1 and EZH2 Activities for Abnormal Histone Methylation and Transcription Network in Malignant Lymphomas. Cell Rep 29, 2321–2337 e2327 (2019). 10.1016/j.celrep.2019.10.083

27 Loh, L. J. et al. Generation of spinal cord organoids from human induced pluripotent stem cells caudalised to a lumbar fate. Sci Rep (2026). 10.1038/s41598-026-45679-8

28 Buchner, F. et al. Synchronous 3D patterning of diverse CNS progenitors generates motor neurons of broad axial identity. bioRxiv, 2024.12.13.628384 (2024). 10.1101/2024.12.13.628384

29 Xu, H. J. et al. Generation of functional posterior spinal motor neurons from hPSCs-derived human spinal cord neural progenitor cells. Cell Regen 12, 15 (2023). 10.1186/s13619-023-00159-6

30 Lue, J. K. & Amengual, J. E. Emerging EZH2 Inhibitors and Their Application in Lymphoma. Curr Hematol Malig Rep 13, 369–382 (2018). 10.1007/s11899-018-0466-6

31 He, Y. et al. The EED protein-protein interaction inhibitor A-395 inactivates the PRC2 complex. Nat Chem Biol 13, 389–395 (2017). 10.1038/nchembio.2306

32 Liu, J. P. The function of growth/differentiation factor 11 (Gdf11) in rostrocaudal patterning of the developing spinal cord. Development 133, 2865–2874 (2006). 10.1242/dev.02478

33 Yoon, S. J., Foley, J. W. & Baker, J. C. HEB associates with PRC2 and SMAD2/3 to regulate developmental fates. Nat Commun 6, 6546 (2015). 10.1038/ncomms7546

34 Agalliu, D., Takada, S., Agalliu, I., McMahon, A. P. & Jessell, T. M. Motor neurons with axial muscle projections specified by Wnt4/5 signaling. Neuron 61, 708–720 (2009). 10.1016/j.neuron.2008.12.026

35 Andersen, J. et al. Single-cell transcriptomic landscape of the developing human spinal cord. Nat Neurosci 26, 902–914 (2023). 10.1038/s41593-023-01311-w

36 Yadav, A. et al. A cellular taxonomy of the adult human spinal cord. Neuron 111, 328–344 e327 (2023). 10.1016/j.neuron.2023.01.007

37 Li, X. et al. Profiling spatiotemporal gene expression of the developing human spinal cord and implications for ependymoma origin. Nat Neurosci 26, 891–901 (2023). 10.1038/s41593-023-01312-9

38 Zhang, D. et al. Spatial transcriptomics and single-nucleus RNA sequencing reveal a transcriptomic atlas of adult human spinal cord. Elife 12 (2024). 10.7554/eLife.92046

39 Russ, D. E. et al. A harmonized atlas of mouse spinal cord cell types and their spatial organization. Nat Commun 12, 5722 (2021). 10.1038/s41467-021-25125-1

40 Francius, C. et al. Identification of multiple subsets of ventral interneurons and differential distribution along the rostrocaudal axis of the developing spinal cord. PLoS One 8, e70325 (2013). 10.1371/journal.pone.0070325

41 Qu, Q. et al. High-efficiency motor neuron differentiation from human pluripotent stem cells and the function of Islet-1. Nat Commun 5, 3449 (2014). 10.1038/ncomms4449

42 Dell’Anno, M. T. et al. Human neuroepithelial stem cell regional specificity enables spinal cord repair through a relay circuit. Nat Commun 9, 3419 (2018). 10.1038/s41467-018-05844-8

43 Carcagno, A. L., Di Bella, D. J., Goulding, M., Guillemot, F. & Lanuza, G. M. Neurogenin3 restricts serotonergic neuron differentiation to the hindbrain. J Neurosci 34, 15223–15233 (2014). 10.1523/JNEUROSCI.3403-14.2014

44 Bel-Vialar, S., Itasaki, N. & Krumlauf, R. Initiating Hox gene expression: in the early chick neural tube differential sensitivity to FGF and RA signaling subdivides the HoxB genes in two distinct groups. Development 129, 5103–5115 (2002). 10.1242/dev.129.22.5103

45 Germain, P. et al. Differential action on coregulator interaction defines inverse retinoid agonists and neutral antagonists. Chem Biol 16, 479–489 (2009). 10.1016/j.chembiol.2009.03.008

46 Wu, Q. F. et al. Fibroblast growth factor 13 is a microtubule-stabilizing protein regulating neuronal polarization and migration. Cell 149, 1549–1564 (2012). 10.1016/j.cell.2012.04.046

47 Bosch, M. K. et al. Intracellular FGF14 (iFGF14) Is Required for Spontaneous and Evoked Firing in Cerebellar Purkinje Neurons and for Motor Coordination and Balance. J Neurosci 35, 6752–6769 (2015). 10.1523/JNEUROSCI.2663-14.2015

48 Williams, S. S. et al. Large-scale reprogramming of cranial neural crest gene expression by retinoic acid exposure. Physiol Genomics 19, 184–197 (2004). 10.1152/physiolgenomics.00136.2004

49 Wind, M. et al. Defining the signalling determinants of a posterior ventral spinal cord identity in human neuromesodermal progenitor derivatives. Development 148 (2021). 10.1242/dev.194415

50 Ning, K., Tindel, I., Singh, B. K., Zogu, B. & Ho, R. Generation of human iPSC-derived motor neurons with defined regional identities across the rostrocaudal axis. bioRxiv (2026). 10.64898/2026.10.27.761477

51 Soshnikova, N. & Duboule, D. Epigenetic temporal control of mouse Hox genes in vivo. Science 324, 1320–1323 (2009). 10.1126/science.1171468

52 Narendra, V. et al. CTCF establishes discrete functional chromatin domains at the Hox clusters during differentiation. Science 347, 1017–1021 (2015). 10.1126/science.1262088

53 Metzis, V. et al. Nervous System Regionalization Entails Axial Allocation before Neural Differentiation. Cell 175, 1105–1118 e1117 (2018). 10.1016/j.cell.2018.09.040

54 Ciceri, G. et al. An epigenetic barrier sets the timing of human neuronal maturation. Nature 626, 881–890 (2024). 10.1038/s41586-023-06984-8

55 Sawai, A. et al. PRC1 sustains the integrity of neural fate in the absence of PRC2 function. Elife 11 (2022). 10.7554/eLife.72769

56 Miller, A. K., Sawai, A., Cavanagh, A. E. & Dasen, J. S. PHC2-dependent PRC1 assemblies stabilize motor neuron Hox codes. Development 153 (2026). 10.1242/dev.205707

57 Shi, Y. & Liu, J. P. Gdf11 facilitates temporal progression of neurogenesis in the developing spinal cord. J Neurosci 31, 883–893 (2011). 10.1523/JNEUROSCI.2394-10.2011

58 Rayon, T., Maizels, R. J., Barrington, C. & Briscoe, J. Single-cell transcriptome profiling of the human developing spinal cord reveals a conserved genetic programme with human-specific features. Development 148 (2021). 10.1242/dev.199711

59 Sweeney, L. B. et al. Origin and Segmental Diversity of Spinal Inhibitory Interneurons. Neuron 97, 341–355 e343 (2018). 10.1016/j.neuron.2017.12.029

60 Hayashi, M. et al. Graded Arrays of Spinal and Supraspinal V2a Interneuron Subtypes Underlie Forelimb and Hindlimb Motor Control. Neuron 97, 869–884 e865 (2018). 10.1016/j.neuron.2018.01.023

61 Butts, J. C. et al. Differentiation of V2a interneurons from human pluripotent stem cells. Proc Natl Acad Sci U S A 114, 4969–4974 (2017). 10.1073/pnas.1608254114

62 Hoang, P. T. et al. Subtype Diversification and Synaptic Specificity of Stem Cell-Derived Spinal Interneurons. Neuron 100, 135–149 e137 (2018). 10.1016/j.neuron.2018.09.016

63 Workman, M. J. et al. Large-scale differentiation of iPSC-derived motor neurons from ALS and control subjects. Neuron 111, 1191–1204 e1195 (2023). 10.1016/j.neuron.2023.01.010

