## Supplemental Figures 1_to_11 for "Rapid specification of caudal spinal identities in human iPSC-derived motor neurons through synergistic modulation of PRC2 and morphogenic factors"

Supplemental Figure 1

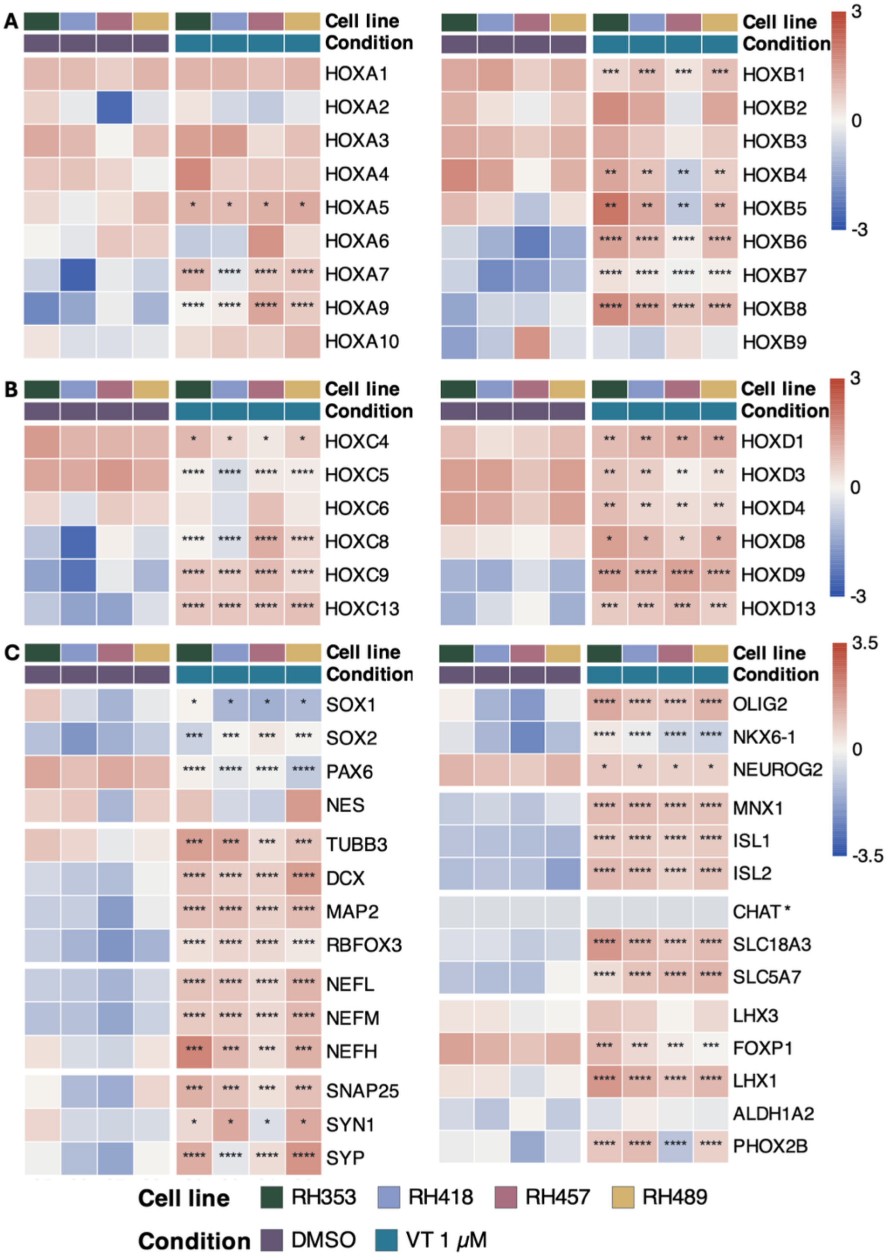


**Supplemental Figure 1. HOX, neural, and motor neuron gene expression across iPSC lines following valemetostat treatment. Related to Figure 2. (A and B)** Sample-level heatmaps of *HOXA* and *HOXB* genes (A) and *HOXC* and *HOXD* genes (B) in day 12 cultures treated with DMSO or 1 µM VT from day 7 to day 12. **(C)** Sample-level heatmaps of neural progenitor and neuronal markers (left) and motor neuron lineage markers (right). Each column represents one sample, with four iPSC lines per condition. Colors show gene-wise z scores of voom-transformed $\log_2$ CPM calculated across samples from all four conditions in the full experiment (Figure 5A). Asterisks within heatmap cells indicate statistical significance for VT versus DMSO based on adjusted *P* values (* $P < 0.05$, ** $P < 0.01$, *** $P < 0.001$, and **** $P < 0.0001$). For each significant gene, the same annotation is repeated across all four VT columns. A gray row with an asterisk after the gene name indicates that the gene fell below the expression threshold.

Supplemental Figure 2

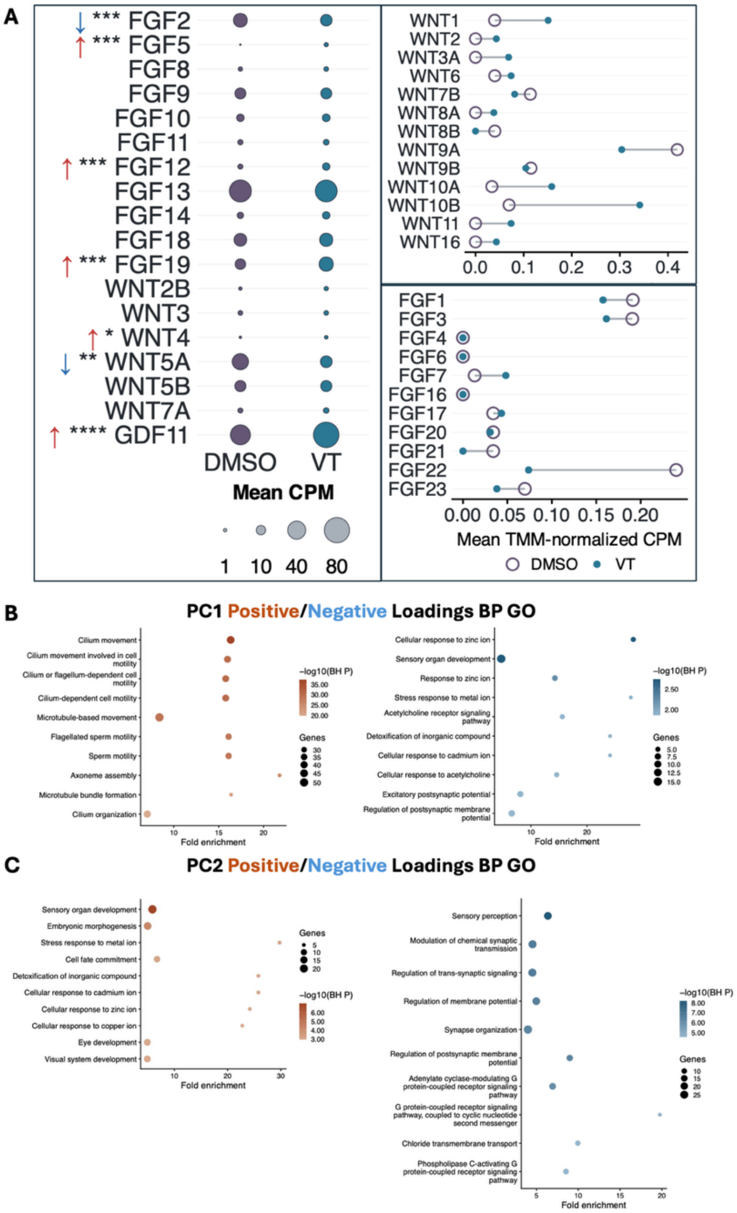



**Supplemental Figure 2. Developmental signaling gene expression and enrichment of principal component loadings. Related to Figure 3. (A)** Expression of FGF and WNT family genes and *GDF11* in DMSO- and VT-treated day 12 cultures. On the left, dot size represents mean linear TMM-normalized CPM across four iPSC lines. Red and blue arrows indicate higher and lower expression with VT, respectively. Asterisks indicate adjusted *P* values (* $P < 0.05$, ** $P < 0.01$, *** $P < 0.001$, and **** $P < 0.0001$). The right-hand plots show mean expression for genes below the expression filter. **(B and C)** GO biological process enrichment for the 250 genes with the strongest positive (red) or negative (blue) loadings on PC1 (B) and PC2 (C), up to ten significant terms per direction. The x axis shows fold enrichment, dot size indicates the number of genes associated with each term, and color intensity represents $-\log_{10}$ of the adjusted *P* value.

Supplemental Figure 3

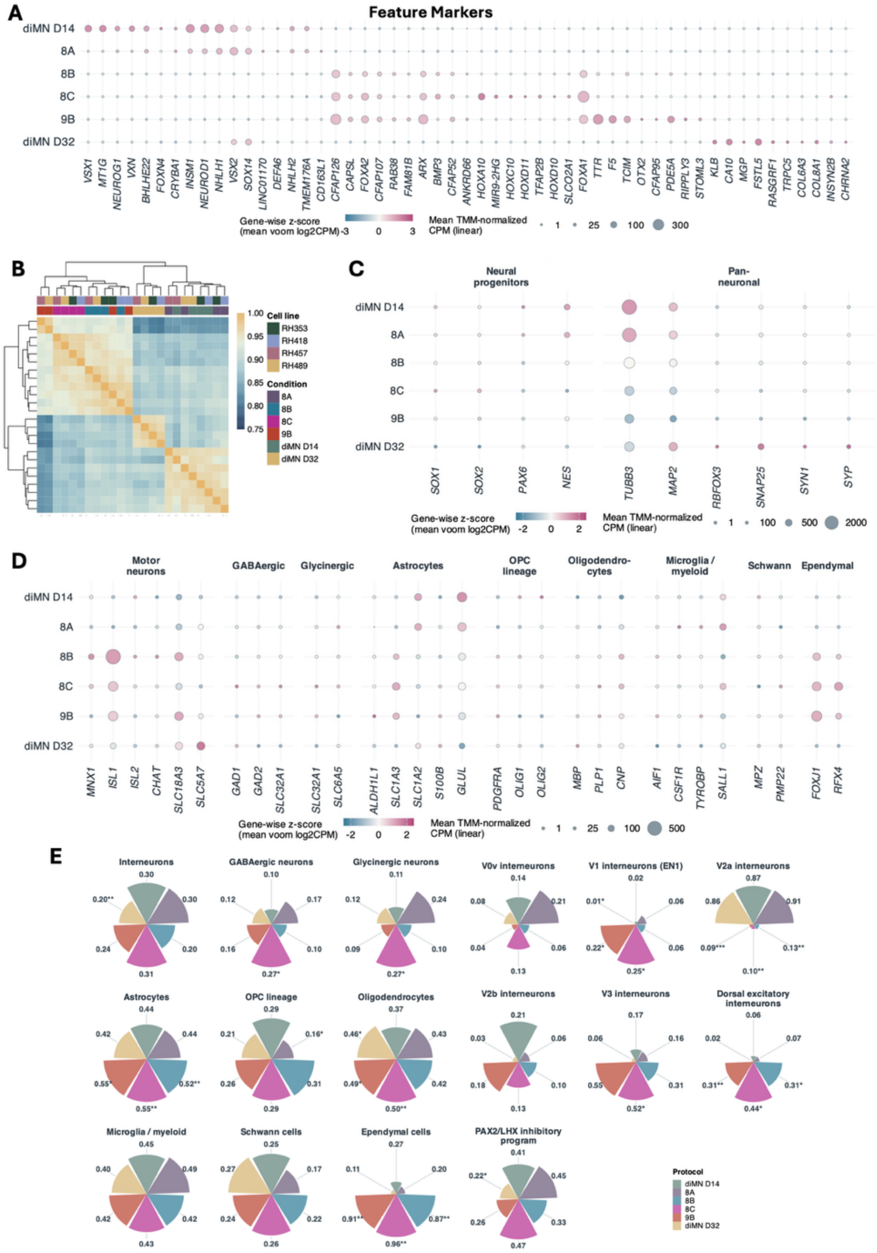


**Supplemental Figure 3. Condition-associated genes and lineage marker profiles across differentiation conditions. Related to Figure 3. (A)** Condition-associated genes identified by comparing each condition with the mean of the other five conditions. The ten significantly upregulated genes with the largest fold changes in each comparison were combined into 53 unique genes. **(B)** Sample-level Pearson correlation heatmap and hierarchical clustering of 24 transcriptomes. Annotation tracks identify the differentiation condition and iPSC line. **(C and D)** Expression of neural progenitor and pan-neuronal markers (C) and markers associated with motor neurons, inhibitory neurotransmitter identity, glial lineages, and ependymal cells (D). In (A), (C), and (D), dot size represents mean linear TMM-normalized CPM across four iPSC lines. Color shows the gene-wise $z$ score of condition-mean voom $\log_2$ CPM. **(E)** Expression-percentile scores for selected neuronal, glial, and ependymal marker sets. The V1 score is based on *EN1*. Sector radii and numbers show mean scores across four iPSC lines, with a separate radial scale for each marker set. Asterisks indicate differences relative to day 14 diMN-NB based on adjusted $P$ values (* $P < 0.05$, ** $P < 0.01$, and *** $P < 0.001$).

Supplemental Figure 4

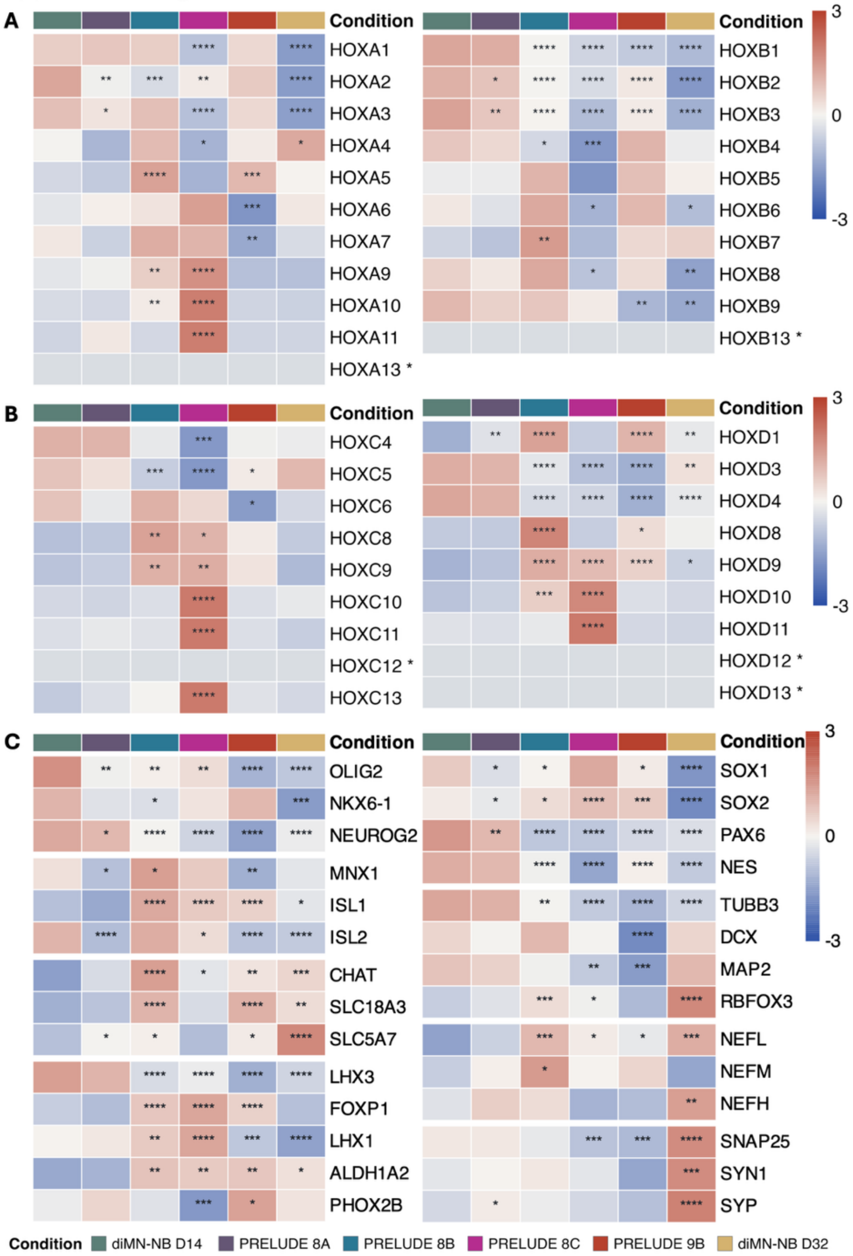


**Supplemental Figure 4. HOX and neural lineage marker expression across PRELUDE and diMN-NB conditions. Related to Figure 4. (A and B)** Heatmaps showing expression of *HOXA* and *HOXB* genes (A) and *HOXC* and *HOXD* genes (B). **(C)** Heatmaps showing motor neuron lineage markers (left) and neural progenitor and neuronal markers (right). For each gene, colors indicate z scores of mean voom $\log_2$ counts per million across the six conditions. Condition means were calculated across four iPSC lines. Asterisks indicate comparisons with day 14 diMN-NB (* adjusted $P < 0.05$, ** adjusted $P < 0.01$, *** adjusted $P < 0.001$, **** adjusted $P < 0.0001$). A gray row with an asterisk after the gene name indicates that the gene fell below the expression filter.

### Supplemental Figure 5

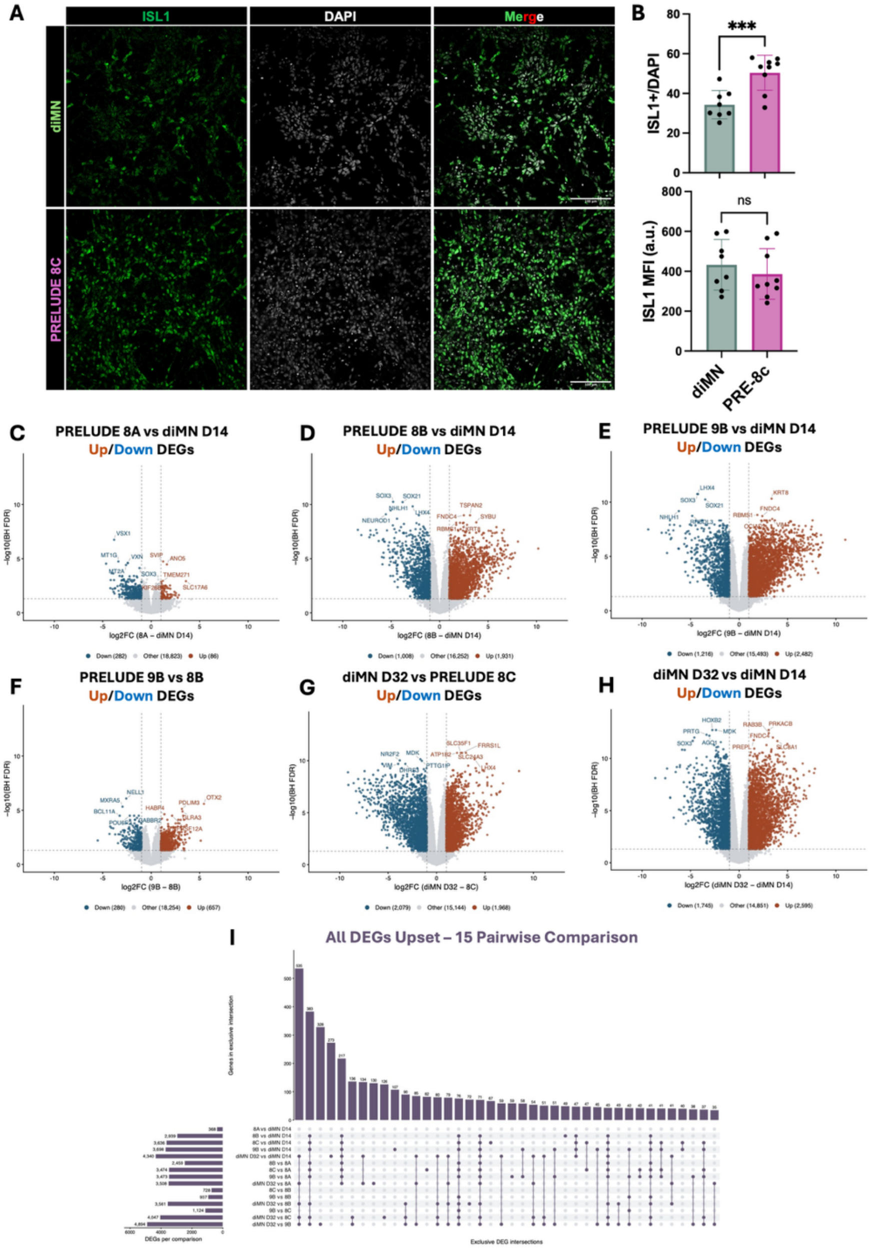



**Supplemental Figure 5. ISL1 immunofluorescence and pairwise transcriptomic comparisons across PRELUDE and diMN-NB conditions. Related to Figure 4. (A)** Representative day 14 immunofluorescence images of diMN-NB and PRELUDE 8C cultures stained for ISL1 (green) and DAPI (gray). Scale bars, 100 µm. **(B)** Percentage of DAPI-positive nuclei expressing ISL1 (top) and background-corrected mean nuclear ISL1 fluorescence (bottom). Each point represents one imaging field. The plotted analysis includes eight diMN-NB fields and nine 8C fields from three iPSC lines. Bars show mean ± SD. Significance was assessed using two-sided unpaired *t* tests on field-level measurements (*** $P < 0.001$). ns, not significant. **(C–H)** Volcano plots for 8A versus day 14 diMN-NB (C), 8B versus day 14 diMN-NB (D), 9B versus day 14 diMN-NB (E), 9B versus 8B (F), day 32 diMN-NB versus 8C (G), and day 32 versus day 14 diMN-NB (H). Red and blue indicate upregulated and downregulated genes, respectively, at Benjamini–Hochberg FDR < 0.05 and $|\log_2 \text{ fold change}| \geq 1$. **(I)** UpSet plot showing the 40 largest exclusive intersections of differentially expressed genes across all 15 pairwise comparisons, with upregulated and downregulated genes pooled.

### Supplemental Figure 6

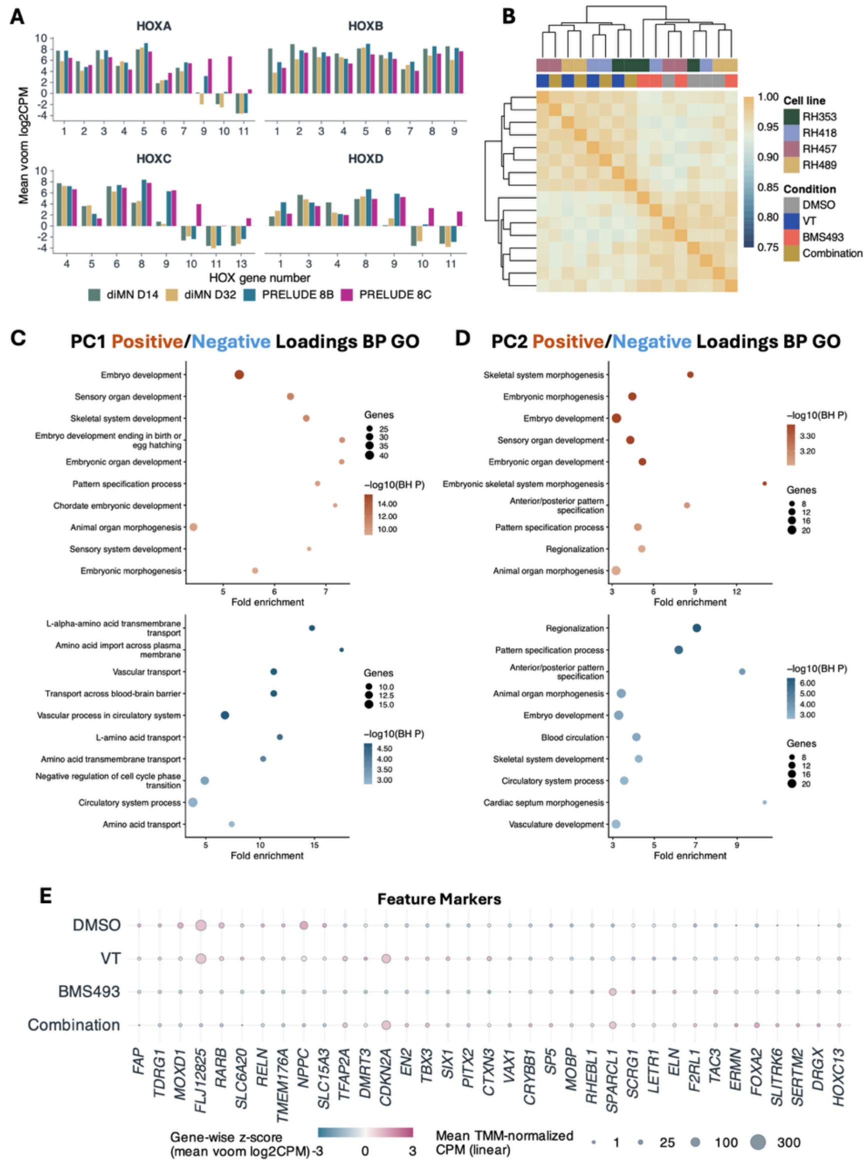



**Supplemental Figure 6. HOX expression and transcriptomic profiles motivating and characterizing RAR inhibition. Related to Figure 5.** **(A)** Mean voom $\log_2$ CPM for genes in the *HOXA*, *HOXB*, *HOXC*, and *HOXD* clusters in day 14 and day 32 diMN-NB and day 14 PRELUDE 8B and 8C cultures. Bars represent means across four iPSC lines per condition. **(B)** Hierarchical clustering of Pearson correlations among individual day 12 samples from the four RAR inhibition experiment groups. Annotation bars identify treatment and iPSC line. **(C and D)** Gene Ontology biological process enrichment for the 250 genes with the strongest positive (top) and negative (bottom) loadings on PC1 (C) and PC2 (D). Dot size indicates gene count, and color indicates $-\log_{10}$ of the adjusted *P* value. **(E)** Feature genes selected by comparing each treatment condition with the mean of the other three conditions. The ten named genes with the largest positive $\log_2$ fold changes at Benjamini–Hochberg FDR $< 0.05$ were selected per condition, and duplicate genes are shown once. Dot color indicates the gene-wise z score of mean voom $\log_2$ CPM across the four conditions. Dot size indicates mean linear TMM-normalized CPM.

### Supplemental Figure 7

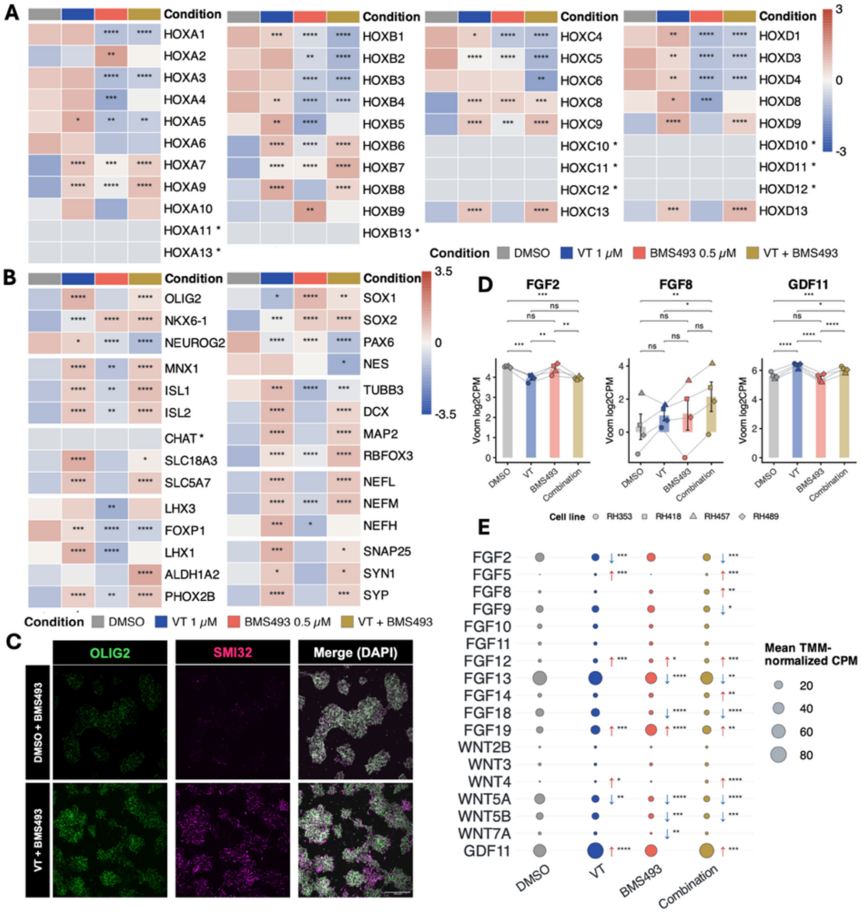


**Supplemental Figure 7. HOX, neural lineage, and developmental signaling responses to VT and BMS493. Related to Figure 5.** **(A and B)** Heatmaps of HOX genes (A) and motor neuron lineage and neural markers (B) across the four day 12 treatment conditions. Colors indicate gene-wise z scores of mean voom $\log_2$ CPM across conditions, with means calculated from four iPSC lines. Asterisks indicate comparisons with DMSO. Gray rows with an asterisk after the gene name indicate genes below the expression filter. **(C)** Representative day 12 immunofluorescence images of BMS493 alone (top) and VT plus BMS493 (bottom). OLIG2 is shown in green, SMI32 immunoreactivity in magenta, and DAPI in gray in the merged images. Scale bar, 200 µm. **(D)** *FGF2*, *FGF8*, and *GDF11* expression across treatments. Bars show mean ± SEM. Points represent individual iPSC lines, with lines connecting matched samples (n = 4 iPSC lines). Brackets mark pairwise comparisons. **(E)** Expression of FGF- and WNT-family genes and *GDF11* across treatments. Dot size indicates mean linear TMM-normalized CPM. Red upward and blue downward arrows indicate increased and decreased expression, respectively, relative to DMSO. Asterisks denote adjusted *P* values (* $P < 0.05$, ** $P < 0.01$, *** $P < 0.001$, **** $P < 0.0001$). ns, not significant.

### Supplemental Figure 8

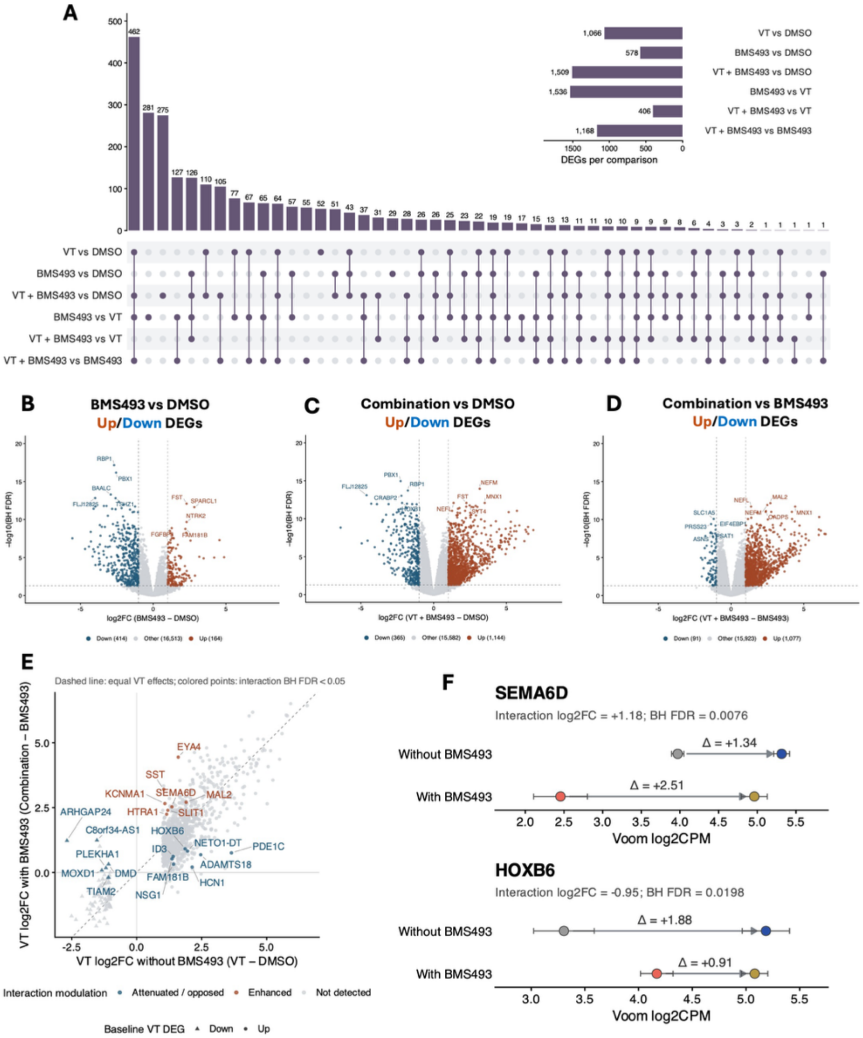


**Supplemental Figure 8. Pairwise transcriptomic comparisons and VT-by-BMS493 interactions. Related to Figure 5. (A)** UpSet plot of the 49 nonempty exclusive intersections across all six pairwise treatment comparisons. Upregulated and downregulated genes were pooled. Horizontal bars indicate the total number of differentially expressed genes in each comparison. **(B–D)** Volcano plots for BMS493 versus DMSO (B), Combination versus DMSO (C), and Combination versus BMS493 (D). Red and blue indicate upregulated and downregulated genes, respectively (Benjamini–Hochberg FDR $< 0.05$ and $|\log_2 \text{ fold change}| \geq 1$). **(E)** VT $\log_2$ fold changes with and without BMS493 for the genes differentially expressed in VT versus DMSO. The dashed line indicates equal VT effects in both contexts. Colored points indicate significant VT-by-BMS493 interactions (Benjamini–Hochberg FDR $< 0.05$), classified by whether BMS493 enhanced, attenuated, or opposed the original VT response. **(F)** Expression profiles for *SEMA6D* and *HOXB6*. Points show mean voom $\log_2$ CPM ± SEM across four iPSC lines. Arrows indicate the direction and magnitude of the mean expression change with VT in the absence or presence of BMS493. The interaction estimates and adjusted *P* values are shown for each gene.

### Supplemental Figure 9

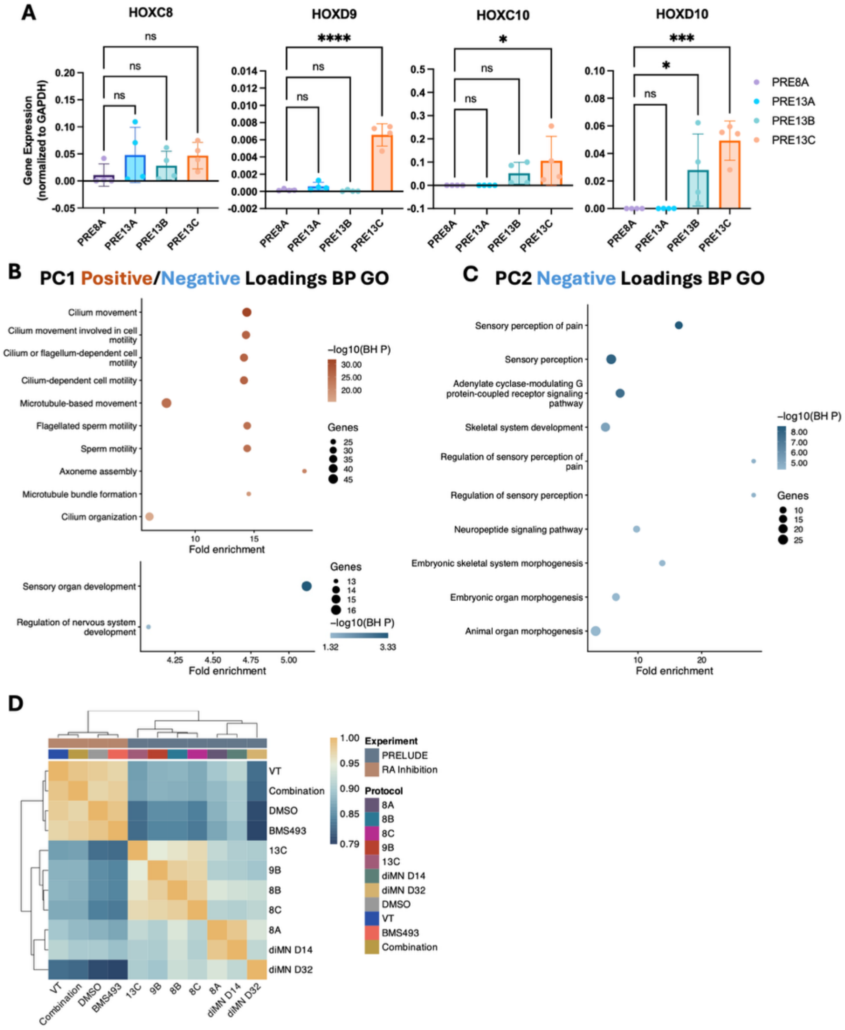



**Supplemental Figure 9. Initial HOX screening and transcriptomic relationships among PRELUDE protocols. Related to Figure 6.** **(A)** Day 14 RT–qPCR measurements of *HOXC8*, *HOXD9*, *HOXC10*, and *HOXD10,* normalized to *GAPDH*. Each point represents one iPSC line (n = 4 per protocol). Bars show mean ± SD. Brackets indicate uncorrected Fisher’s least significant difference (LSD) tests comparing each treatment condition with 8A (*$P < 0.05$, ***$P < 0.001$, and ****$P < 0.0001$). ns, not significant. **(B and C)** Gene Ontology biological process enrichment for the 250 genes with the strongest positive (top) and negative (bottom) PC1 loadings (B) and the 250 genes with the strongest negative PC2 loadings (C) from the PCA in Figure 6B. Dot size indicates gene count, and color indicates $-\log_{10}$ of the adjusted P value. **(D)** Hierarchical clustering of Pearson correlations across 20,665 retained expression features using jointly normalized, batch-adjusted condition-mean voom $\log_2$ CPM for all 11 conditions, including the seven conditions in Figure 6C and the four day 12 conditions from the RAR inhibition experiment in Figure 5.

Supplemental Figure 10

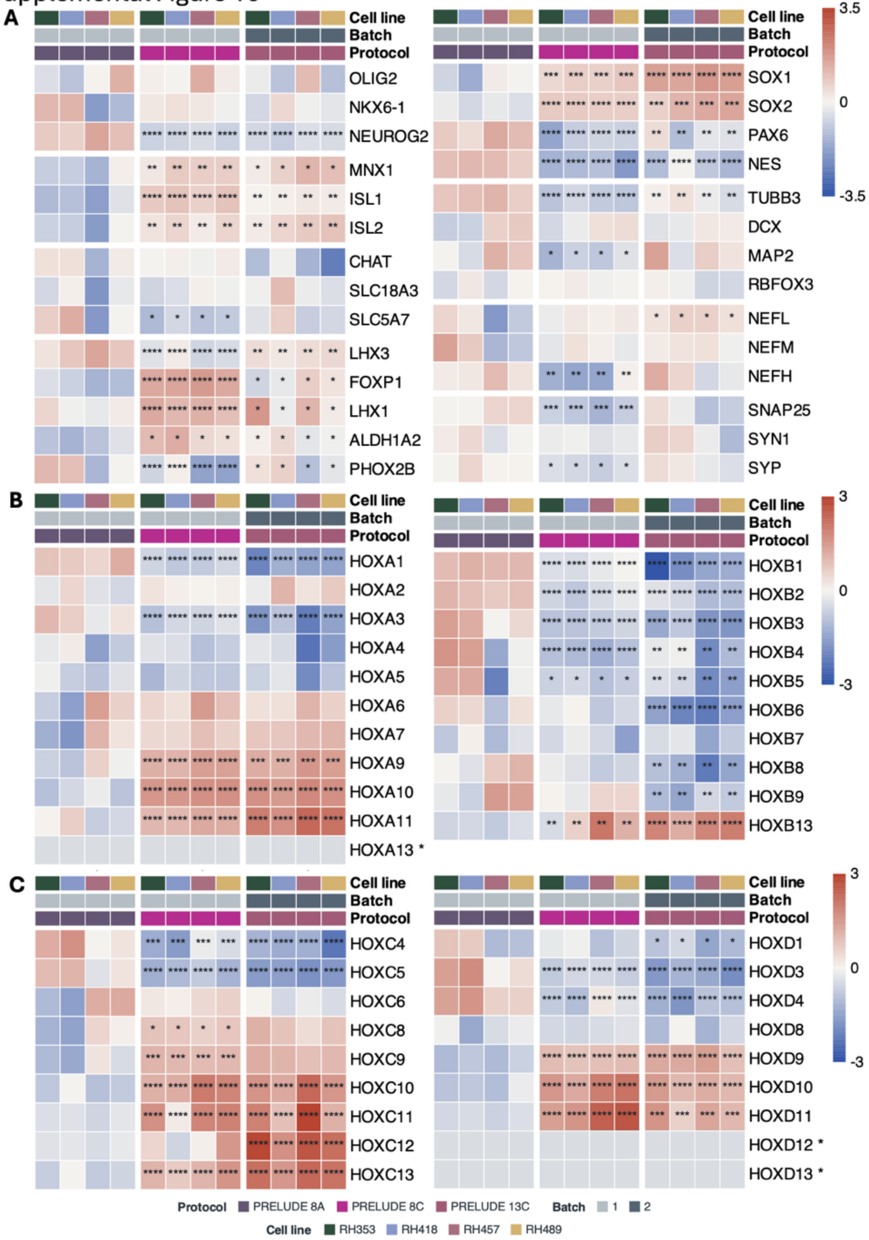



**Supplemental Figure 10. Neural lineage marker and HOX expression in PRELUDE 8A, 8C, and 13C. Related to Figure 6. (A)** Heatmaps of motor neuron lineage markers (left) and neural markers (right). **(B and C)** Heatmaps of *HOXA* and *HOXB* genes (B) and *HOXC* and *HOXD* genes (C). Each column represents one biological RNA sample. Colors indicate gene-wise z scores of batch-adjusted voom $\log_2$ CPM. Annotation bars identify the iPSC line, differentiation batch, and protocol. The 8A columns show the original batch 1 samples. Asterisks in the 8C and 13C columns show the corresponding protocol-level comparisons with 8A from the integrated model. The same significance annotation is shown for each line within a protocol (* adjusted $P < 0.05$, ** adjusted $P < 0.01$, *** adjusted $P < 0.001$, **** adjusted $P < 0.0001$). Gray HOX rows with an asterisk after the gene name indicate genes below the expression filter.

### Supplemental Figure 11

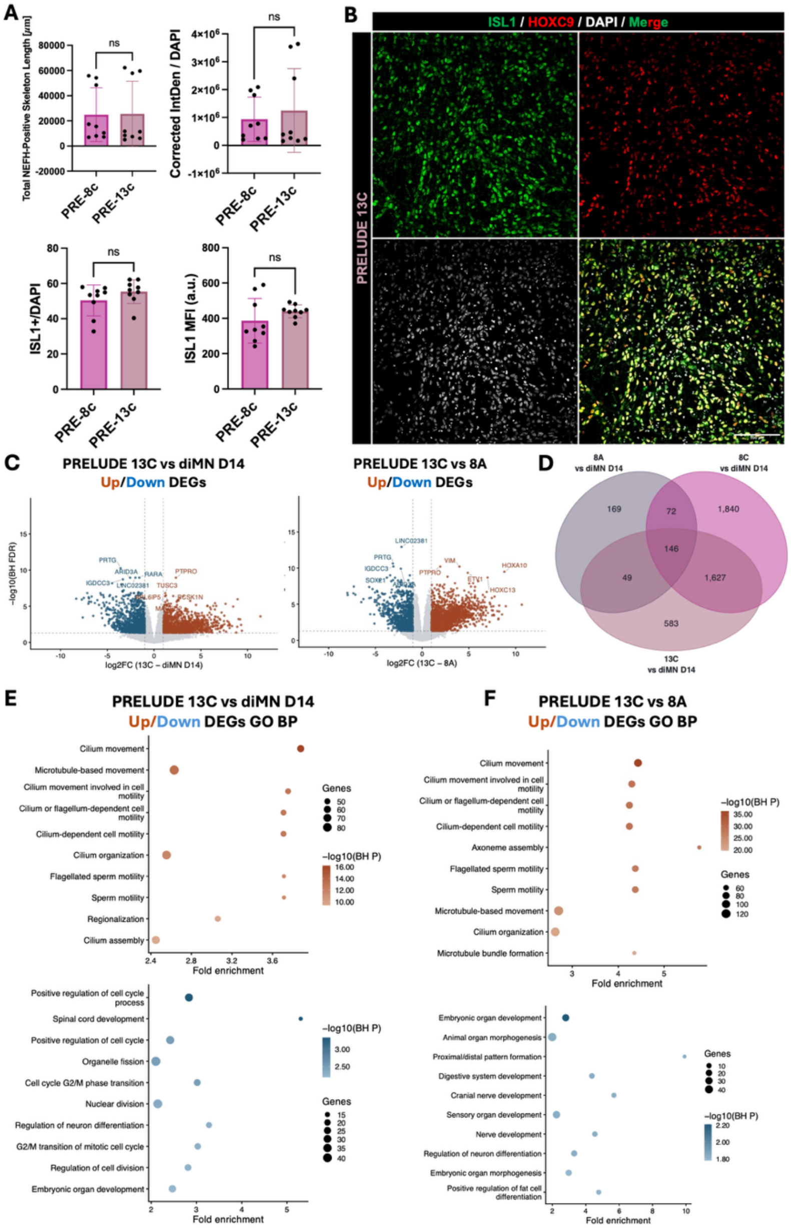



**Supplemental Figure 11. Immunofluorescence and transcriptomic comparisons of PRELUDE 13C. Related to Figure 6. (A)** Quantification of total NEFH-positive skeleton length, background-corrected integrated NEFH fluorescence per DAPI-positive nucleus, the percentage of DAPI-positive nuclei expressing ISL1, and background-corrected mean nuclear ISL1 fluorescence in day 14 8C and 13C cultures. Each point represents one imaging field (nine fields per protocol from three iPSC lines). Bars show mean ± SD. Comparisons used two-sided unpaired $t$ tests at the field level. ns, not significant. **(B)** Representative day 14 image of 13C cultures stained for ISL1 (green), HOXC9 (red), and DAPI (gray). Scale bar, 100 µm. **(C)** Volcano plots of 13C versus diMN-NB D14 (left) and 13C versus 8A (right). Red and blue indicate upregulated and downregulated genes, respectively (Benjamini–Hochberg FDR $< 0.05$ and $|\log_2 \text{ fold change}| \geq 1$). **(D)** Overlap of differentially expressed genes in 8A, 8C, and 13C relative to diMN-NB D14, with upregulated and downregulated genes pooled. Counts indicate exclusive intersections. **(E and F)** Gene Ontology biological process enrichment for genes upregulated (top) or downregulated (bottom) in 13C relative to diMN-NB D14 (E) or 8A (F). Dot size indicates gene count, and color indicates $-\log_{10}$ of the adjusted $P$ value.
